# Inflammatory traits shape gastric intestinal metaplasia in an altered epigenetic landscape

**DOI:** 10.64898/2026.12.10.772121

**Authors:** Hilmar Berger, Simeng Liu, Gabriela Vallejo Flores, Xia Xue, Alvaro Quevedo, Shihan Wang, Lucas Riedel, Miriam Kiene, Alexander Link, Peter Malfertheiner, Christian Denecke, Michael Sigal, Mi Yang, Pengyuan Zheng, Thomas F. Meyer

## Abstract

Intestinal metaplasia (IM) of the stomach is a precancerous condition that arises during chronic Helicobacter pylori infection, yet it remains unclear to what extent the metaplastic phenotype is embedded in the epithelium or sustained by its surroundings. Here we use ex vivo culture, which separates epithelium from its niche, to profile IM epithelial cells from two populations, in Germany and China, by transcriptome, exome and genome-wide DNA methylation analysis. Metaplastic cells can be propagated ex vivo and retain an IM-associated transcriptional and epigenetic profile. Activation of intestinal programmes is nevertheless reduced relative to IM in vivo and to cultured primary intestinal cells, and IM cells show deficits in absorptive lineage differentiation, not apparent in vivo, indicating a dependence on cues absent from culture. Analysis of the stromal compartment identifies deregulated signalling in IM and nominates candidate factors including NRG1 and BMP6. Across both cohorts and independent published data sets we find a conserved pattern of CpG methylation rewiring enriched at AP-1-associated regulatory regions, implicating inflammatory pathway activation in the chromatin remodelling that accompanies IM. Chronic inflammation may thus leave a durable epigenetic imprint, while stromal and immune signals sustain the metaplastic phenotype, opening new avenues for therapeutic intervention.

## Introduction

Gastric cancer (GC) remains a significant global health concern and a leading cause of cancer-related mortality worldwide. Intestinal metaplasia (IM), associated with chronic inflammation caused by infection with *Helicobacter pylori* (*Hp*) and considered a precancerous lesion associated with GC^1^, is the occurrence of intestinal-like cells of both the absorptive and secretory lineages in the stomach.

Intestinal metaplasia is commonly divided into one form showing a phenotype more thoroughly resembling intestinal tissue, including a complete morphological replacement of gastric epithelial cells by intestinal cells, and the appearance of specialized cells like Paneth cells (complete IM, CIM) and one that shows a mixture of gastric and intestinal features (incomplete IM, IIM). What exactly drives this difference is unclear so far. Understanding the intricate interplay between genetic, environmental, and molecular factors that underlie IM’s development is crucial for both early diagnosis and the design of targeted interventions. Research efforts in recent years^2–5^ have delved into deciphering the molecular alterations associated with IM. Insights into the molecular basis of IM could potentially reveal novel therapeutic targets for halting its progression to GC. In addition, the role of the metaplastic niche in the emergence and maintenance of the IM phenotype is still unclear.

We here used ex-vivo cultures of gastric epithelium to propagate epithelial cells obtained from biopsies of IM and control sites to numbers required for unbiased molecular profiling for alterations in gene expression, epigenetic modifications and DNA mutations. In particular, we show how these systems yield new insights into factors relevant for maintenance of the IM phenotype and on epigenetic signatures of pre-IM signaling.

## Results

### Identity of cultured intestinal metaplasia and healthy gastric samples

We extracted cells from IM and non-IM stomach sites and cultured cells either as single-cell derived clonal (CC) or polyclonal organoid (PC) cultures (Fig. 1a, b). We derived 48 clonal cultures from 3 patients in the CC cohort and 54 polyclonal samples from 27 patients in the PC cohort as well as additional healthy stomach and intestinal (small intestine, colon) controls. Phenotyping by shallow RNA sequencing was performed after induction of differentiation to identify samples that showed the clearest IM or non-IM phenotypes (Supplementary Table S1). To select maximally representative samples of each condition for DNA mutation and methylation analyses we applied a score of intestine-specific vs stomach-specific epithelial gene expression from published organoid data sets^28,29^ and chose optimal biopsy pairs from the same patients. We selected 10-12 clonal samples each from 3 patients in CC and 20 samples from 10 patients in PC for further characterization using WXS and DNA-methylation profiling. Single-cell derived clones from the CC cohort obtained from the same biopsy showed a strong similarity in expression overall (Supplementary Fig. 1a) and in the intestinal vs. stomach score (Supplementary Fig. 1b) indicating a clonal nature of IM glands and preservation of the initial phenotype in culture.

**Figure 1:**
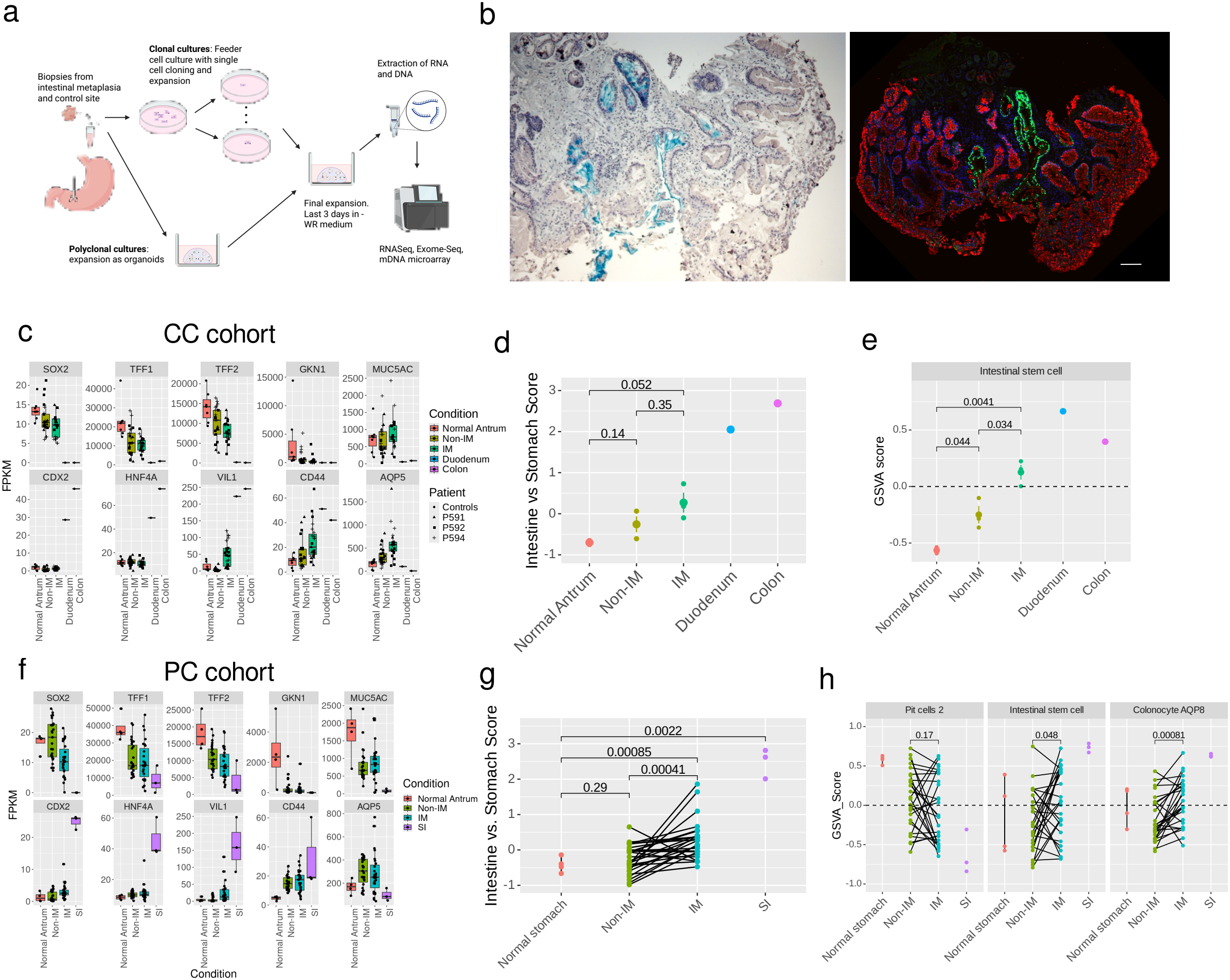
Ex-vivo cultures of intestinal metaplasia preserve the intestinal phenotype. a) Scheme of experimental design. Biopsies were taken from metaplastic and non-metaplastic sites in the same stomach and cultured either first on feeder cells as single cell clones followed by organoid culture before harvesting in the CC cohort or without cloning in the PC cohort b) Alcian blue staining (100x magnification) and immunofluorescence staining (red: MUC5AC, green: CDX2) of a representative IM sample (patient 592 of the CC cohort). Size bar represents 100 µm c) and f) Expression levels of gastric marker genes SOX2, TFF1, TFF2, GKN1 and MUC5AC, intestinal markers CDX2, HNF4A, VIL1 and IM markers CD44 and AQP5 in normal antrum controls, non-IM and IM samples from affected stomachs and intestinal control biopsies d) and g) Difference between average expression of intestinal colon signature and stomach signature genes in normal antrum controls, non-IM and IM samples and intestinal control samples. Values over brackets denote p-values of an unpaired t-test e) and h) GSVA scores of scRNA derived intestinal stem cell score in normal antrum controls, non-IM and IM samples and intestinal control samples. Values and symbols over brackets denote p-values of an unpaired t-test (CC cohort) or paired t-test (PC cohort, IM vs. non-IM). c: total n=48 clones from 3 patients (denoted by shape), n=2 normal stomach, n=1 each for duodenum and colon; d, e: dots represent average of all clones for each patient, n=3; f, g,h: n=27 patients with IM/Non-IM each, n=3 SI, n=4 healthy stomach). Two-sided paired t-test was used between IM and non-IM groups, two-sided unpaired t-test for all other comparisons.

Whole exome sequencing showed overall comparable numbers of somatic mutations in the samples of the CC cohort across all conditions. In both cohorts, somatic single-base substitution (SBS) numbers were about 50-100 per sample with 0-20 InDels per sample. In accordance with other studies, only few mutations were found in known cancer driver genes^38^ and none in genes previously associated with IM like SOX9, FBXW7 or ARID1A (Supplementary Figure 1 c,d).

Published scRNA-Seq data from healthy gut^22^ and healthy and diseased stomach^5^ was integrated and used to characterize the identity of metaplastic cells in comparison to physiological cell populations from both organs. Cells from stomach, small (proximal, SI) and large (distal, LI) intestine clustered apart from each other, with goblet cells from the whole intestine and enteroendocrine cells from all organs clustering together, respectively (Supplementary Fig. 2a-c). Stomach samples from IM sites contained cells that clustered with intestinal stem cells or proximal enterocytes from SI and goblet cells. The proportion of intestinal-like cells increased with the annotated IM severity, as expected (Supplementary Fig. 2c). We did not identify relevant numbers of Paneth cells or cells similar to distal mature epithelial cells (colonocytes) in IM, indicating a mainly proximal and incomplete intestinal phenotype of IM cells in this dataset.

We used the combined scRNA-seq data to derive signatures for all intestinal and gastric (healthy and IM) cell types and identified marker genes consistently overexpressed in any of the subsets (Supplementary Fig. 2d, Supplementary Table S3). As expected, the intestinal transcription factor CDX2 was expressed at higher levels in more distal parts of the gut (stomach < SI < LI), consistent with its role in caudal gut development, and was also upregulated in IM associated populations compared to healthy stomach (Supplementary Fig. 2e, f). We also identified REG4 as a gene upregulated in IM-associated cell populations (Supplementary Fig. 2g), in agreement with it being a direct target of CDX2^35,36^. It is intriguing to speculate that the anti-apoptotic role of REG4^37^ might promote the spread of IM cells in the stomach.

### IM Phenotype in *ex-vivo* cultured cells shows a weaker differentiation level

RNA-Seq was performed on all samples after induction of differentiation to characterize their phenotype. We could show a maintained, but lower gastric marker gene expression in IM samples of both cohorts (e.g. SOX2, TFF1/2, MUC5AC, GKN1), but found only a slight increase of intestinal markers (e.g. CDX2, HNF4A, VIL1). AQP5 and CD44 as recently proposed markers of IM were upregulated in both cohorts compared to non-IM and healthy samples (Fig 1 c, f). To test for a consistent shift of the transcriptomic programs towards intestine despite lack of marker expression we scored average expression across signature genes differentially expressed between colon and stomach organoids^28,29^. We found significantly higher colon-associated vs. stomach associated scores in IM of both cohorts compared to healthy stomach, however, these scores did not reach the levels of intestinal cells cultured under similar conditions (Fig. 1 d, g).

We also scored enrichment of scRNA-seq derived intestinal and stomach signatures (see above) in *ex-vivo* cultured samples. We found a significant increase of intestinal stem cell associated gene expression in both cohorts (Fig. 1e, h). *In-vivo*, IM cells typically express markers of the brush border like for example alkaline phosphatase (AP, ALPI), aminopeptidase (ANPEP) and early goblet marker SPINK4, although the expression varies between complete and incomplete forms. We assessed expression of those markers in our samples and validated our findings across several published data sets from primary epithelial cell organoid cultures of human stomach and intestine and *in-vivo* intestinal metaplasia and healthy stomach samples (Methods; Fig. 2a, Supplementary Fig. 3a). In our *ex-vivo* samples (both CC + PC cohort), we found no relevant expression of brush border enzymes (i.e. proximal enterocyte markers) and only very low expression of SPINK4. Distal enterocyte markers (AQP8, CA1, CLCA4) were not expressed in our ex-vivo samples (data not shown).

**Figure 2:**
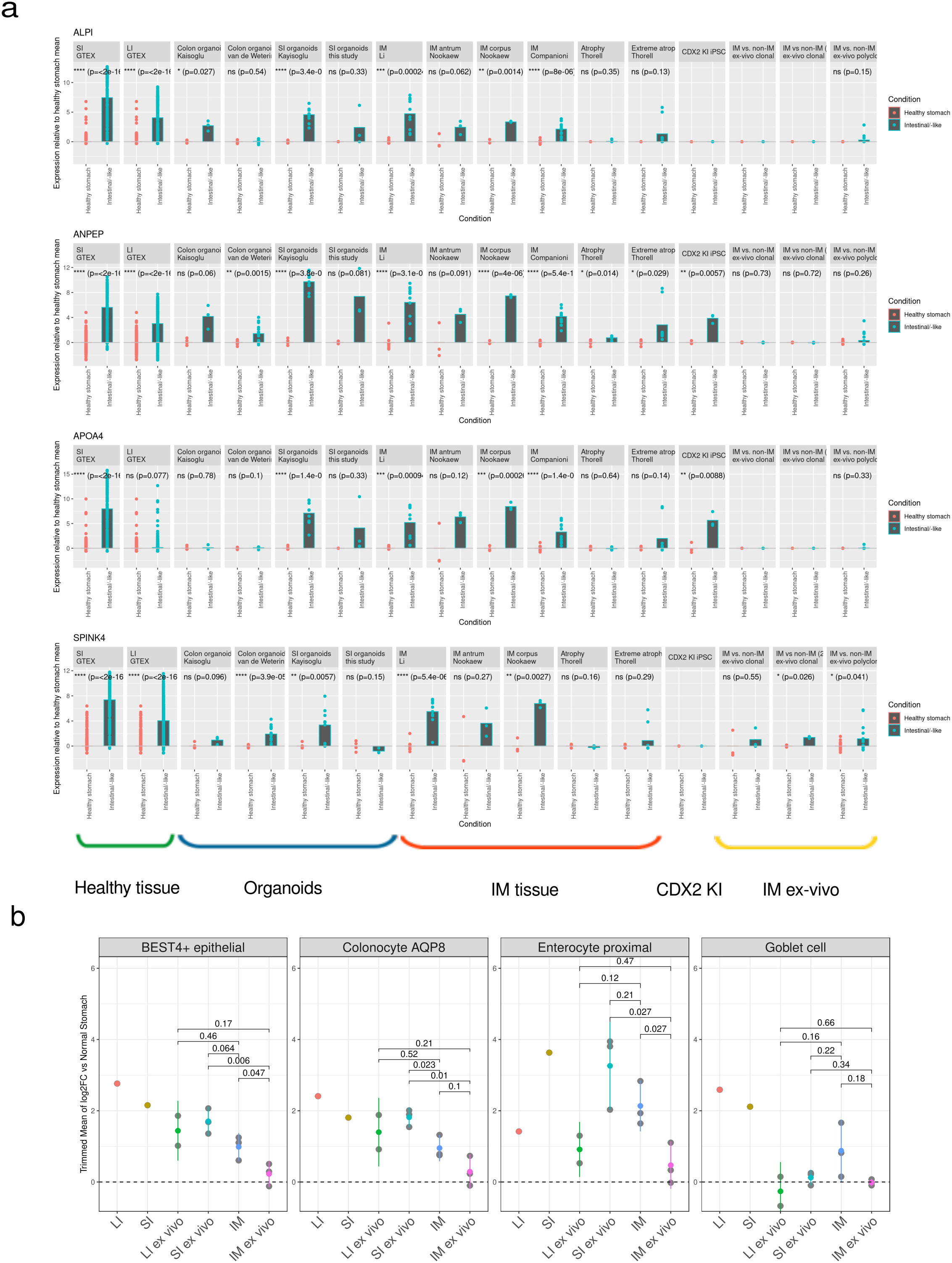
Ex-vivo IM cells show differentiation deficit in the absorptive lineage. a) Expression of intestinal marker genes relative to healthy stomach or non-IM stomach samples for *in-vivo* intestine, *ex-vivo* intestinal organoids, *in-vivo* IM, CDX2 knock-in and *ex-vivo* IM samples from this study. Values and symbols denote unadjusted p-values of an unpaired t-test. Dots represent independent samples. b) Trimmed mean of log2-fold changes between LI, SI, *ex-vivo* LI or SI organoids, *in-vivo* IM and *ex-vivo* IM (representing CC and PC cohorts from this study and scRNA data from Yue et al.) and healthy stomach or non-IM for genes in selected intestinal subpopulation expression signatures. Values over brackets denote unadjusted p-values of an unpaired, two-sided t-test. Dots represent mean score of an independent data set.

In contrast, we observed that most *in-vivo* metaplasia cohorts and also healthy intestinal epithelial cells cultured as organoids under comparable conditions show clear upregulation of proximal and partially distal intestinal markers including those for enterocytes, colonocytes, goblet and Paneth cells. Globally, signature genes for intestinal cell types showed lower average fold changes between intestinal-type to stomach-type cells in *ex-vivo* cultured IM samples compared to healthy tissue, organoids cultured under similar conditions and IM/healthy stomach tissue (Fig. 2a, Supplementary Fig. 3a). We also found only comparably weak expression of transcription factors CDX2 and absent expression of ISX and HNF4G in *ex-vivo* IM compared to IM tissue and *ex-vivo* intestinal cells.

To extend these findings beyond single marker genes and to gauge the relative expression change for subpopulation-specific signatures, we computed the average fold change for genes in intestinal and stomach scRNA derived signatures between either intestinal cells and healthy stomach or IM samples and non-IM stomach. We applied this method to *in-vivo* small and large intestine from the GTEX project, *ex-vivo* cultured intestinal and stomach organoids, *in-vivo* IM and non-IM or *ex-vivo* IM and non-IM from our studies and a recently published study^4^. While for *ex-vivo* cultured intestinal primary cells the average scores of differentiated absorptive subpopulations (AQP8+ Colonocytes, BEST4+ epithelial cells and proximal enterocytes) compared to stomach reached comparable levels to *in-vivo* cells, *ex-vivo* cultured IM cells showed significantly lower average differences to non-IM stomach than *in-vivo* tissue samples (Fig. 2b).

We wondered if the lack of differentiation identified in our samples might be related to the IIM/CIM type of samples in our cohorts. We used published bulk and scRNA Seq samples of IM tissue and IM organoids to check the differentiation capacity in relation to the expression of IIM and CIM markers. To this end, we analyzed bulk RNAseq data of IM tissue and corresponding IM organoids of a recently published study^4^. When comparing expression of brush border genes SI and ANPEP in tissue to organoids of the same samples we found that some samples showed a strong drop (log2FC < -2), which we classified as differentiation deficient, while other samples did not show a strong decrease (differentiation sustained). Gastric markers and intestinal marker CDX2 maintained the expression between tissue and organoids in both classes (Supplementary Figure 4a). A recent study investigating the molecular phenotype of CIM and IIM^38^ identified markers lost in IIM organoids compared to CIM organoids. We similarly observed a stronger drop in the deficient sample group from tissue to organoid for genes found to be absent in differentiation in IIM organoids, like ALDOB, MTTP and RBP2 (Supplementary figures 4b and 4c).

Importantly, for the majority of those brush border markers there was no strong and significant difference in tissue expression between both groups (Supplementary figure 4c). We also observed higher expression of REG1B, a marker found to be expressed higher in CIM organoids in the sustained group, in addition to Paneth cell markers DEFA5 and DEFA6 in tissue of cases with sustained SI/ANPEP expression (Supplementary figure 4c). These findings indicate a large overlap of differentiation sustained/deficient samples with CIM/IIM phenotypes. scRNA data of samples from the same bulk-RNA cohort showed a predominance of immature enterocytes with only weak or absent expression of brush border enzymes and a deficit of fully differentiated enterocytes compared to IM tissue even after removal of Wnt and R-spondin (Supplementary figure 4d). Only one sample of the sustained sample group showed strong SI and ANPEP upregulation in Wnt/R-spondin deficient medium (Supplementary figure 4e). These results, together, indicate that IIM, while showing a differentiation of enterocytes in vivo comparable to CIM, shows a clear enterocyte differentiation deficit ex-vivo even under common differentiation conditions. In line with those findings, in our cohorts only a single sample from the PC cohort and none of the CC cohort showed relevant expression of brush-border enzymes (Supplementary figures 4f and 4g), indicating a predominance of IIM among our samples. These findings suggest that intestinal like-cells from IM *ex-vivo* samples remain in a relatively undifferentiated stage and lack expression of most of the absorptive lineage markers, hinting towards additional factors missing in gastric culture medium that might boost the expression of intestinal programs.

We speculated that differences in secreted stromal factors might provide cues for proper differentiation of IM cells *in-vivo.* We leveraged existing scRNA data of healthy and IM tissues to identify factors upregulated in stromal cell subsets in IM and estimated cell-cell interactions within IM tissues and normal tissues. We identified several signaling pathways with upregulated ligands produced by stromal cells and receptors expressed in epithelial cell subpopulations, among them neuregulin signaling (NRG1), TGF-beta signaling (TGFB2), HGF signaling (HGF), BMP signaling (BMP6), canonical (WNT2B) and non-canonical (WNT5B) Wnt signaling, among others (Fig. 3a-c; Supplementary Tables S4-S6). Several of those genes were also upregulated in a distinct bulk RNA-Seq data set^24^ of IM samples compared to non-atrophic gastritis (Fig. 3d). Those ligands are interesting candidates for validation in future studies.

**Figure 3:**
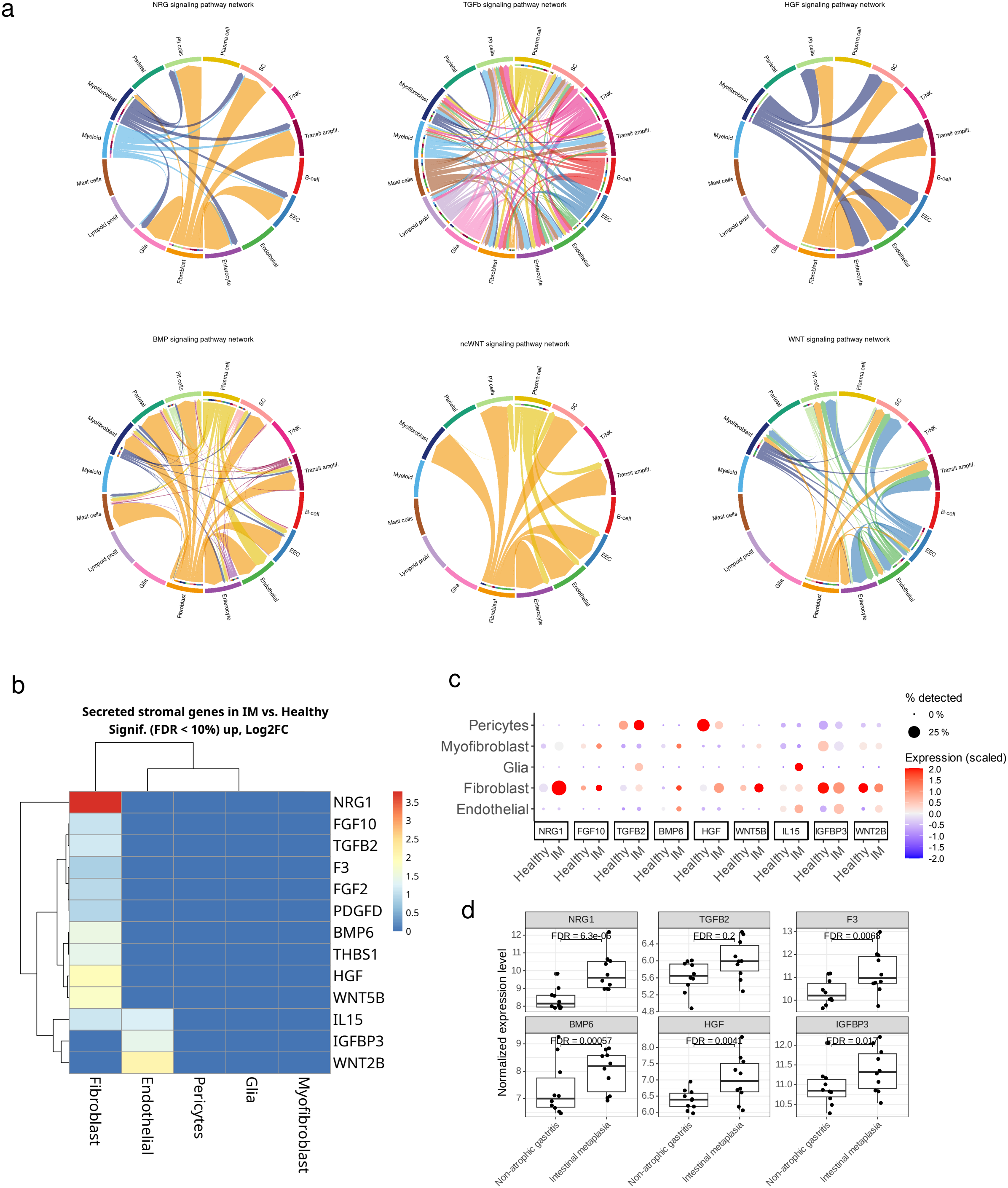
IM deregulates stromal phenotype and alters growth factor landscape. a) CellChat chord diagrams of predicted interactions between IM subpopulations for the NRG, TGF-beta, HGF, BMP, ncWNT and WNT signaling pathways derived from scRNA data of GSE249874 b) Heatmap of log2 fold changes of significantly up-regulated (FDR<5%, log2FC > 1 at least in one comparison) genes corresponding to secreted proteins in stromal cells of IM samples (GSE249874) compared to healthy stomach samples (GSE263018). c) Expression of selected markers from b) across cell types in healthy and IM scRNA samples d) Expression of selected markers from b) in a published bulk-RNA dataset^24^ of non-atrophic gastritis and intestinal metaplasia samples. Values denote the adjusted p-value (FDR) for differences (DESeq2 Wald test) between both conditions. Dots are independent samples; n=10 per group.

### Methylation profiling identifies a conserved pattern of methylation changes in IM

Stable phenotypic changes as found in our IM samples compared to healthy epithelial cells without existing somatic mutations indicate epigenomic fixation of the phenotype. We measured DNA methylation across samples and compared our results with other published data sets of metaplasia and healthy intestine. Genome-wide CpG methylation profiling using micro-arrays showed a strong within-biopsy similarity of clonally derived IM and non-IM samples in the CC cohort (Supplementary Fig. 5a), proving the epigenomic robustness during culture. IM samples clustered clearly apart from non-IM and healthy (sleeve-resection) stomach samples (Supplementary Fig. 5b). These results show that intestinal metaplasia, independently from the strength of expression of intestinal programs, is based on a strongly preserved deviation away from a physiological gastric epigenotype.

We further compared our data to a published Whole Genome Bisulfite Sequencing (WGBS) based DNA methylation atlas^19^ from different organs. While showing platform bias when only gastric samples were included (Fig. 4a), when including a large number of organs including intestine and using methylation values averaged by organ and condition, gastric samples from both platforms clustered together (Fig. 4b), indicating that top variable genes between organs are stably measured across platforms. To identify similarity between our samples and other organs more in depth, we also determined the similarity of each individual sample and all organs (Fig. 4c). Interestingly, the deviation in similarity from healthy stomach to non-IM and IM did not progress in a clear direction towards intestinal samples, posing the question of the nature and driver of DNA methylation changes. Only a single sample out of 13 IM samples showed a clear deviation towards intestinal profiles (Fig. 4c).

**Figure 4:**
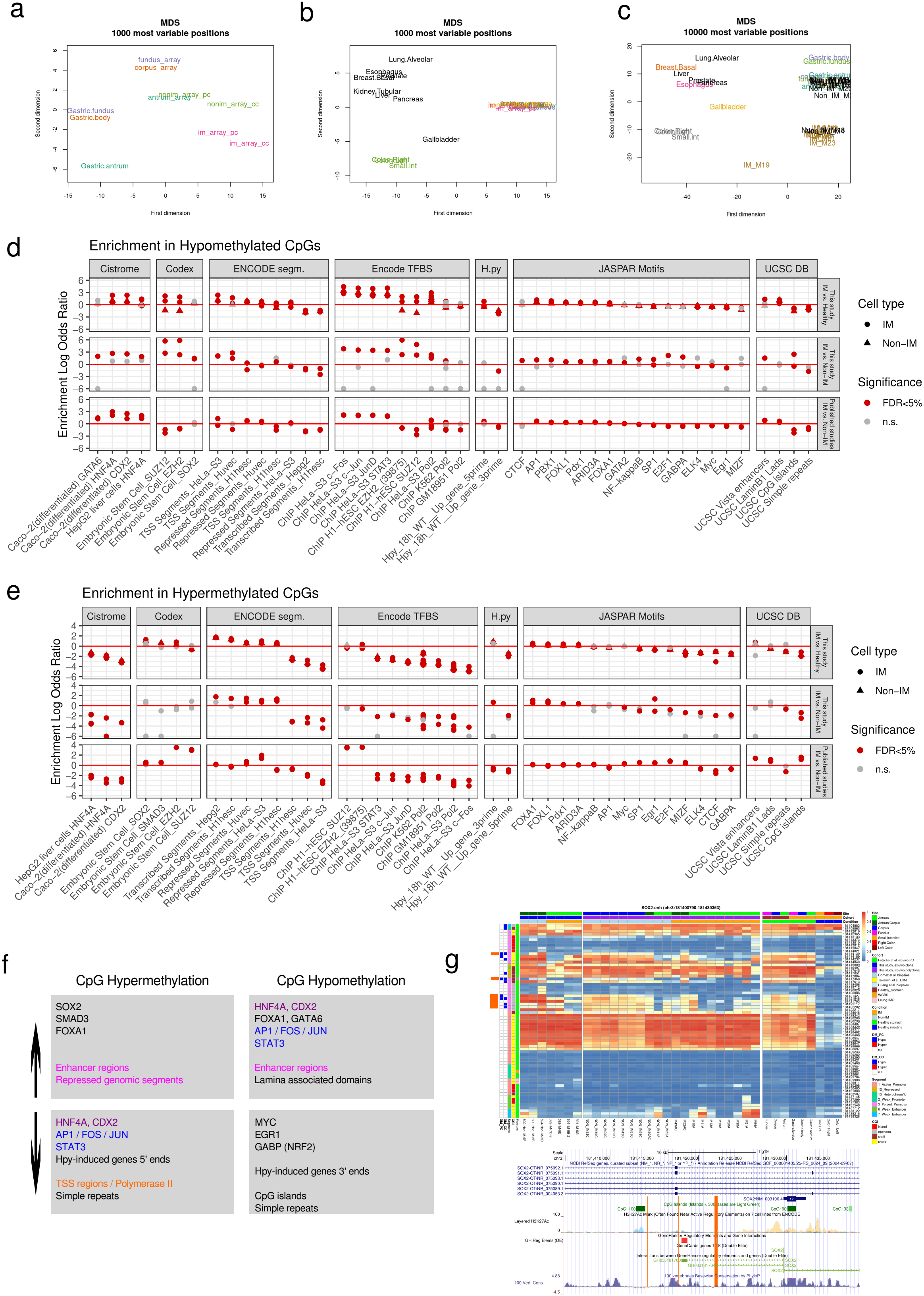
IM leads to a stable DNA-CpG Methylation phenotype with links to AP-1 signaling. a) MDS plot of averaged methylation profiles (top 1000 most variable positions) in healthy stomach array, IM/non-IM arrays from CC and PC cohorts and stomach WGBS-samples from a human cell atlas^19^ b) MDS plot of averaged methylation profiles (top 1000 most variable positions) in healthy stomach array, averaged IM/non-IM arrays from CC and PC cohorts and WGBS-samples from different tissues of the human cell atlas c) MDS plot of averaged methylation profiles (top 1000 most variable positions) in healthy stomach array, individual IM/non-IM arrays from PC cohort and averaged WGBS-samples from different tissues of the human cell atlas d, e) Log odds ratios of enrichment of significantly hypomethylated (d) or hypermethylated (e) CpGs in selected genomic regions derived from Cistrome DB, Codex, Encode segmentation, Encode Transcription Factor Binding Sites, JASPAR DB TF motifs and genomic regions defined in the UCSC genome browser. Individual regions were selected from those among the top 10 significant entries in each data base and sample ranked by log odds ratio in at least one comparison. Top panel: Comparison of IM or non-IM (CC cohort) samples to healthy stomach antrum samples from this study. Middle panel: Comparison of IM to non-IM samples from this study. Bottom panel: Published studies: IM vs. non-IM of *ex-vivo* organoids (GSE210995) or laser-dissected glands (GSE220511). Color denotes significance (FDR < 5% of two-tailed hypergeometric test). Non-IM samples in the top panel are indicated by triangular shape. Encode TFBS DB might contain more than one region for the same TF from different experiments, resulting in more than one point per sample. f) Summary of enrichment results from d-e g) Top: Heatmap of DNA methylation beta values across CpGs of the SOX2 locus showing (left to right) samples of the CC cohort, PC cohort, averaged healthy stomach arrays and averaged WGBS samples from stomach and intestine regions. Orange bars at the left indicate differentially methylated regions highlighted in the genome view below. Blue or red bars at the left indicate significantly hypo- or hypermethylated CpGs in CC and/or PC cohorts. Additional color bars at the left show genomic segment type, CpG islands and intergenic/genic features. Colors on top indicate sampling site, condition and cohort. Bottom: SOX2 and partial SOX2-OT genome loci from UCSC genome browser. Orange bars indicate differentially methylated regions near potential enhancer sites.

To identify possible CpG methylation changes that might be involved in the emergence of the phenotype, we compared DNA methylation levels genome-wide. Since the site of sampling was slightly biased to antrum for IM samples and towards corpus for non-IM, we compared IM to non-IM and also to healthy antrum samples from bariatric surgery specimens^20^.

To assess functional associations of differentially methylated CpGs we used Locus Overlap Analysis (LOLA)^16^ to identify enriched genomic annotations (e.g. TF binding sites, genome segments, TF binding motifs etc.; Methods) among hypo- or hypermethylated CpGs in our data and two published IM DNA methylation datasets using the same platform^4,21^.

Across datasets, we found consistent enrichment for genomic regions associated with specific transcription factors and regulatory or chromatin-state associated types (Fig. 4d, e) using several genomic data bases. In particular, we find that methylation changes in IM in general are associated with enhancer regions and repressed chromatin, decreased occupancy of polymerase II or a location far from transcription start sites. Sites associated with gastric transcription factors SOX2 and GATA6 are enriched among differentially methylated CpGs, while those binding intestinal TFs CDX2 and HNF4A are depleted among hypermethylated and enriched among hypomethylated sets. We find an association of sites binding AP-1 factors FOS and JUN/JUND with decreased hypermethylation and increased hypomethylation (Fig. 4d-f). An increase of hypomethylation in IM in late-replicating regions, which are often nuclear lamina associated, was also recently found in another study^39^.

AP-1 signaling is activated as a consequence of a variety of different signaling pathways, including TNF, IL1B, TGF-beta, ErbB-signaling and others, many of which are activated in inflammatory conditions and some of which correspond to altered stromal signals in IM (see above). To understand the importance of AP-1 associated genomic sites in stomach vs. other organs, we used the methylation data from the WGBS atlas to compare epithelial cells from several organs (colon, SI, esophagus, breast, liver, pancreas, kidney) to stomach antrum derived cells. Strikingly, we found that AP-1 associated sites were also differentially present when assessing differentially methylated sites of several organs. Similar to AP-1 associated CpG sites found to be hypomethylated in IM compared to healthy stomach, those sites were also enriched among hypomethylated CpGs in colon, SI and many other organs compared to healthy stomach (Supplementary Fig. 6a). In contrast to CpGs hypermethylated in IM, there was a depletion of AP-1 associated sites only for hypermethylated CpGs in esophagus compared to stomach, but not to any other organs including small and large intestine (Supplementary Fig. 6b). Overlaps between AP-1 member (c-Fos, c-Jun) associated CpGs hypermethylated in IM and those between healthy organs compared to healthy stomach were slightly larger for small intestine and for hypermethylation slightly larger for esophagus specific CpGs (Supplementary Fig. 6c). These findings strongly suggest an influence of signaling in chronically inflamed gastric tissue on the epigenome, leaving a lasting footprint of chronic gastritis.

We inspected several differentially methylated genes and found that we could identify similar methylation changes in IM vs. non-IM conditions to those found between intestine and healthy stomach. This was true for several transcription factors, e.g. HOXA3 (Supplementary Fig. 7a). Interestingly, we also found hypomethylation in enhancer regions upstream of SOX2, which were similarly hypomethylated in intestinal compared to stomach healthy epithelial cells (Fig. 4g). These changes might be instrumental in a fixation of decreased expression of gastric transcription factors in IM.

## Discussion

By analyzing a cohort from Germany consisting of 48 clones derived from 3 IM patients and a cohort from China comprising 27 patients, we aimed to elucidate the molecular landscape of IM. Notably, the research employed a multidimensional approach, integrating RNA-Seq, exome sequencing, and DNA-methylation profiling to provide a comprehensive view of IM’s molecular attributes. To validate our findings, the study draws upon various datasets for comparison and analysis, including single-cell RNA-Seq data, gene expression and DNA methylation microarrays, and RNA-Seq datasets from healthy and diseased contexts. This integrative approach ensures a robust assessment of the molecular characteristics of IM. The investigation encompasses the identification of IM-specific cellular subpopulations through scRNA-Seq data analysis, shedding light on the diversity of metaplastic cells and their resemblance to physiological cell types.

Remarkably, *ex-vivo* IM samples show a much weaker expression phenotype of genes and signatures associated with intestinal absorptive lineages compared to *in-vivo* IM samples. While it is known that some intestinal lineages like goblet and Paneth cells are underrepresented in standard organoid cultures for intestinal primary cells even under standard differentiation conditions (i.e. removal of Wnt and R-spondin) and require specific reagents to increase the output of those lineages, this is usually not the case for absorptive lineages. Other studies^3^ have reported arrested epithelial IM subpopulations that show only partial expression of intestinal programs or an increased dependence on BMP signaling to induce full differentiation^38,40^. The different behavior of *ex-vivo* IM samples compared to *ex-vivo* intestinal samples might therefore hint towards additional factors produced in the stroma or by immune cells in the IM condition which sustain the phenotype. We have presented results from scRNA and RNA-Seq data indicating potential pathways and agents that could be involved in this signaling currently lacking in *ex-vivo* cultures. Interestingly, one of the secreted factors of IM associated stroma is BMP6, which in a heterodimer with BMP2 or BMP4 can increase the activity of the latter two considerably^40^. NRG1 is a member of the EGF-family of ligands. Increased BMP4 expression in IM has been shown previously^41^, and the combined effect of BMP and EGF signaling for maturation of gastric cells has been demonstrated recently^42^, which might affect incompletely converted IIM more than CIM.

A second major insight from our study is the existence of a clear pattern of methylation changes that seem to be guided only partially by the new intestinal transcription factor networks including CDX2 and HNF4A, which rather seem to have a protective role on unmethylated sites and to induce hypomethylation. Instead, methylation changes accumulate at sites associated with gastric TFs like SOX2 and GATA6 and in repressed regions, possibly due to downregulation of those factors in the process of intestinalization. Another strong factor favoring mainly loss of methylation seems to be signaling through the transcription factor complex AP-1, associated with a large number of signaling pathways connected to inflammation, cellular stress etc. and clearly activated in chronic gastritis. Hypermethylation seems to be favored on enhancer sites. Intriguingly, we partially observe similar changes in the non-IM samples of the CC cohort compared to healthy stomach, potentially indicating that these processes might act globally in inflamed stomachs, leading to IM only once certain relevant genomic sites have been hit. Comparison of the pattern of methylation changes in IM to those already existing between healthy antrum and other organs indicates that similar differences already exist between healthy intestine and stomach but also between other organs and stomach. The fact that similar differences, above all in AP-1 associated sites, also exist in comparison with other organs apart from colon and SI strongly suggests that these changes are not constrained to a purely intestinal program but are linked to a more global role for AP-1 transcription factors in development and disease. Interestingly, a recent study^43^ indicates that AP-1 is responsible for enhancer selection and chromatin remodeling with a broad variety of other transcription factors. This suggests that AP-1 overexpression during inflammation might shift accessibility and TF binding in stomach cells towards profiles found typically in other related organs.

While this study offers a comprehensive analysis of IM’s molecular characteristics, certain limitations should be acknowledged. The cohorts’ sample sizes are relatively small, necessitating cautious interpretation of the findings. In addition, for in-depth DNA profiling we selected IM and non-IM samples with particularly clear transcriptional phenotypes based on shallow RNA-Seq and intestinal versus gastric scores, and some analyses in the CC cohort relied on multiple clones per patient rather than large numbers of independent patients. Histological subtyping into incomplete (IIM) and complete (CIM) metaplasia was not available for our cohorts; we therefore inferred subtype from marker expression, which indicated a predominance of IIM, and direct histological confirmation in future cohorts would strengthen this assignment. These design choices may introduce selection bias and limit the generalizability of formal statistical comparisons. Future research with larger cohorts and longitudinal analyses could provide a more detailed understanding of the dynamics of IM development and progression.

The findings presented here might indicate a larger influence of the microenvironment of intestinal metaplasia cells on their fate towards carcinogenesis and indicate specific epigenetic changes related to inflammatory signals, pointing towards an even greater role of chronic inflammation on development of preneoplastic stages.

## Materials and Methods

### Samples

Samples were collected, measured and analyzed separately in two cohorts (Berlin/Magdeburg and Zhengzhou, in the following called CC (clonal culture) and PC (polyclonal culture) cohorts, respectively).

For the CC cohort, patients with gastric metaplasia were recruited for this study under approval of the Ethics committee of Otto-von-Guericke University Magdeburg (reference 80/11). Gastric intestinal metaplasia was diagnosed histologically according to the updated Sydney system. Biopsies were taken from paired metaplastic and non-metaplastic sites accompanied by a blood sample for germline comparison. Gastric tissue samples were processed within 3 h after removal. Healthy, non-gastritis controls of the CC cohort were obtained from individuals undergoing sleeve resection under Charité ethics approvals EA1/058/11 and EA1/129/12.

In the PC cohort, patients with IM were enrolled after informed consent under approval number K201811 of the Medical Ethics Committee of the Fifth Affiliated Hospital of Zhengzhou University. A piece of IM tissue and a piece of surrounding normal gastric tissue were extracted utilizing biopsy forceps. Half of the IM and normal tissue was designated for fixation in paraformaldehyde (PFA), while the other half was reserved for cell culture.

The classification of IM tissue was verified by the local pathologists.

### Cell culture and differentiation

Epithelial cells were isolated from biopsies by collagenase digestion. In the CC cohort, early passages of derived metaplastic and non-metaplastic cells were submitted to cell cloning on irradiated feeder cells (Supplementary methods). Robust single cell colonies were selected and expanded during three to four passages until enough cells for further experiments were obtained. In the PC cohort or to obtain feeder-cell free and differentiated samples in the CC cohort, cells were grown as organoid cultures (Supplementary methods) and kept without Wnt3a and Rspo1 for the final three days before harvest.

### RNA and DNA sample preparation

Organoids were collected after cell differentiation in culture media depleted for Wnt and Rspo1 and RNA and DNA was isolated using the AllPrep DNA/RNA Micro Kit (Qiagen Nr. 80284, CC cohort) or the AllPrep DNA/RNA/miRNA Universal Kit (Qiagen Nr. 80224, PC cohort). RNA quality was measured by Agilent 2100 Bioanalyzer (Agilent Technologies, CA, USA). Genomic DNA was extracted with DNeasy Blood & Tissue kit (Qiagen Nr. 69506) from patient-matched blood for exome sequencing in the CC cohort. 1µg of each sample was sent for DNA and RNA sequencing.

### DNA and RNA Sequencing

RNA from the CC cohort was sequenced as 150 bp single ends on an Illumina HiSeq-3000 after poly-A enrichment. DNA from the CC cohort was subjected to whole exome sequencing after enrichment using the Agilent SureSelect-XT Human Exome V6+UTR kit (Kit Nr. 5190-8881) as 2x151 bp paired ends according to manufacturer instructions and using a low-input protocol.

RNA from the PC cohort was sequenced on an Illumina Novaseq platform and 150 bp paired-end reads were generated after polyA-enrichment. DNA from the PC cohort was efficiently enriched from 0.4 μg genomic DNA using Agilent SureSelect Human All Exon V6 (Agilent USA, Catalog#: 5190-8864) according to the manufacturer’s protocol. Libraries were sequenced on Illumina platforms with PE150 strategy in Novogene Bioinformatics Technology Co., Ltd (Beijing, China).

### Sequence Analysis

For the PC cohort, reads with adapter contamination (>10 nucleotides aligned to the adapter, allowing ≤ 10% mismatches), more than 10% uncertain bases in either one of the paired reads or more than 50% low quality (Phred quality < 5) were discarded.

BWA^6^ was used to map WXS reads to human genome version hg38. Somatic variants were called using GATK and MuTect2 while following best practice recommendations^7,8^, by comparing IM samples to corresponding blood DNA samples for the CC cohort. For the PC cohort, we identified variants that were private to IM relative to paired non-IM gastric tissue. CNVs were called using Control-FREEC^9^.

RNA-Seq reads were mapped to human genome version hg38 with HISAT2^10^, using splice sites from Ensembl_Homo_sapiens.GRCh38.98^11^ and quantified using featureCounts^12^ using the same gene model.

### Differential expression analysis

Differential expression was assessed using DESeq2^44^ R package. Normalization was performed either using the FPKM method or using variance stabilizing transformation (VST) as provided by DESeq2. The resulting P-values were adjusted using the Benjamini and Hochberg’s approach for controlling the false discovery rate.

### DNA Methylation Analysis

DNA was isolated from whole blood or tissue by using DNeasy Blood and Tissue Kit (Qiagen). The purity and concentration of DNA was estimated using Nanodrop 2000 (Thermo) / Qubit3.0. Then 500 ng DNA of each sample was bisulfite-converted using EZ DNA Methylation Kits (Zymo Research, USA), thus converted products were put into 850K BeadChips in accordance with manufacturer instructions (Illumina).

Methylation array data was analyzed using R package ChAMP^13^ and normalized using method SWAN^14^. Differential methylation was determined using R package limma^15^. Enrichment of genomic regions of interest was computed using locus overlap analysis (LOLA^16^). Functional enrichment among differentially methylated genes was performed using R package enrichR^17^ and enrichment of MsigDB^18^ gene sets was performed using Fisher’s exact test in R. We used published WGBS data from healthy stomach and intestine (GSE186458^19^), published DNA methylation array data from healthy stomach (GSE141660^20^) and intestinal metaplasia (GSE1031861^2^, GSE220511^21^) as well as from *ex-vivo* cultured IM organoid cultures (GSE210995^4^) to validate and compare our results. Probes with poor detection (detection P-value > 0.01 in more than 1% of samples), known cross-reactivity, or single nucleotide polymorphisms at the CpG or single-base extension sites were removed, and sex chromosome probes were excluded from downstream analyses.

### Additional data sets

We used additional data sets for comparison and analysis, including scRNA-Seq data from IM and gastritis^5^, scRNA-Seq Gut Cell Atlas^22^, IM *in-vivo* RNA-seq^23,24^, IM *in-vivo* gene expression microarray^25,26^, healthy gut organoids RNA-seq^27^, healthy colon organoids and stomach organoids gene expression microarray (meta-analysis)^28,29^, *ex-vivo* IM organoids^4^ as well as human tissue samples from the GTEX project^30^. Data denoted CDX2 KI (Fig. 2a, Supplementary Fig. 3a) derive from a CDX2 knock-in model of induced intestinal conversion in a gastric background^45^.

To study changes in the stromal compartment of the stomach we integrated data from GSE206785^31^, GSE249874^32^, GSE263018^33^ and the Stomach encyclopedia dataset^34^ to build a stomach scRNA reference dataset. Stromal cells from IM and healthy control conditions were taken from GSE249874 and the stomach encyclopedia data sets.

### Statistics and reproducibility

No statistical method was used to predetermine sample size; cohort sizes were determined by the availability of paired metaplastic and non-metaplastic biopsies yielding viable cultures. From the initial full cohort of either clonal or polyclonal samples collected, we scored the strength of the intestinal or gastric phenotype and subjected only the samples with the clearest phenotype to further profiling. This was done to handle cases where cells growing from biopsies did not correspond to the initial morphological phenotype. For the clonal (German) cohort, several normal stomach controls showing increased CDX2 values, potentially due to harvest at higher passage number, were excluded after scoring. Experiments were not randomized and investigators were not blinded to group allocation, as group assignment followed the histological diagnosis of the source biopsy and all primary measurements were generated by automated sequencing and array pipelines.

Comparisons between IM and paired non-IM samples from the same patient used two-sided paired t-tests; comparisons between independent groups used two-sided unpaired t-tests. For differential gene expression, P-values from DESeq2 Wald tests were adjusted using the Benjamini-Hochberg procedure and an FDR below 5% was considered significant unless stated otherwise. Enrichment of genomic annotations among differentially methylated CpGs was assessed by two-tailed hypergeometric tests with Benjamini-Hochberg correction. P-values reported in Fig. 2 and Supplementary Fig. 3 are unadjusted and serve as descriptive indicators of consistency across independent datasets rather than as confirmatory tests.

In the CC cohort, multiple single-cell-derived clones were obtained from each of three patients. Comparisons involving clonal samples were interpreted descriptively, and patient-level summaries were used where formal tests are reported (Fig. 1d, e). Exact sample sizes for each comparison are given in the corresponding figure legends. R 4.2.2 was used for analysis.

## Supporting information

Supplementary Table S1 - Sample Description

Supplementary Table S2a - Antibodies

Supplementary Table S2b - Culture Media

## Author contributions

Conceptualization: TFM, HB, GVF, PZ, MY, SL, PM, AL; Data curation: HB, XX, AQ; Formal analysis: HB, XX; Funding acquisition: TFM, PZ, MY; Investigation: HB, GVF, SL; Methodology: HB, GVF; Resources: TFM, PZ, PM, AL, CD, MS; Software: HB, XX; Supervision: TFM, PZ, MY; Visualization: HB; Writing original draft: HB, XX, SL, GVF; Writing, review and editing: TFM, MY, PM, AL, MS, AQ; Project administration: TFM, PZ, MY; Coordination: TFM.

## Acknowledgements

We thank the clinical teams at Otto-von-Guericke University Hospital Magdeburg, Charite Universitaetsmedizin Berlin and the Fifth Affiliated Hospital of Zhengzhou University for patient recruitment and sample collection, and the patients who donated tissue for this study.

Declaration of AI-assisted writing: All scientific content, analyses, interpretations, and final text were written and edited by the authors. The manuscript language and organization were revised with AI-assisted editorial support under author direction. AI based changes required author verification and approval.

## Data availability

Raw sequencing data (RNA-seq and whole-exome sequencing) and raw DNA methylation array data (IDAT files) will be deposited at the European Genome-phenome Archive and made available under controlled access, in line with patient consent and applicable data protection requirements.

## References

1. Correa, P., Haenszel, W., Cuello, C., Tannenbaum, S. & Archer, M. A MODEL FOR GASTRIC CANCER EPIDEMIOLOGY. The Lancet 306, 58–60 (1975).

2. Huang, K. K. et al. Genomic and Epigenomic Profiling of High-Risk Intestinal Metaplasia Reveals Molecular Determinants of Progression to Gastric Cancer. Cancer Cell 33, 137–150.e5 (2018).

3. Huang, K. K. et al. Spatiotemporal genomic profiling of intestinal metaplasia reveals clonal dynamics of gastric cancer progression. Cancer Cell 41, 2019–2037.e8 (2023).

4. Yue, S. S. K. et al. Divergent lineage trajectories and genetic landscapes in human gastric intestinal metaplasia organoids associated with early neoplastic progression. Gut 10.1136/gutjnl-2024-332594 (2024) doi:10.1136/gutjnl-2024-332594.

5. Zhang, P. et al. Dissecting the Single-Cell Transcriptome Network Underlying Gastric Premalignant Lesions and Early Gastric Cancer. Cell Reports 27, 1934–1947.e5 (2019).

6. Li, H. & Durbin, R. Fast and accurate short read alignment with Burrows-Wheeler transform. Bioinformatics 25, 1754–1760 (2009).

7. McKenna, A. et al. The Genome Analysis Toolkit: A MapReduce framework for analyzing next-generation DNA sequencing data. Genome Res. 20, 1297–1303 (2010).

8. Van der Auwera, G. A. et al. From FastQ Data to High-Confidence Variant Calls: The Genome Analysis Toolkit Best Practices Pipeline. Current Protocols in Bioinformatics 43, 11.10.1–11.10.33 (2013).

9. Boeva, V. et al. Control-free calling of copy number alterations in deep-sequencing data using GC-content normalization. Bioinformatics 27, 268–269 (2011).

10. Kim, D., Paggi, J. M., Park, C., Bennett, C. & Salzberg, S. L. Graph-based genome alignment and genotyping with HISAT2 and HISAT-genotype. Nat Biotechnol 37, 907–915 (2019).

11. Cunningham, F. et al. Ensembl 2019. Nucleic Acids Res 47, D745–D751 (2019).

12. Liao, Y., Smyth, G. K. & Shi, W. featureCounts: an efficient general purpose program for assigning sequence reads to genomic features. Bioinformatics 30, 923–930 (2014).

13. Morris, T. J. et al. ChAMP: 450k Chip Analysis Methylation Pipeline. Bioinformatics 30, 428–430 (2014).

14. Fortin, J.-P., Triche, T. J., Jr & Hansen, K. D. Preprocessing, normalization and integration of the Illumina HumanMethylationEPIC array with minfi. Bioinformatics 33, 558–560 (2017).

15. Ritchie, M. E. et al. limma powers differential expression analyses for RNA-sequencing and microarray studies. Nucleic Acids Res 43, e47 (2015).

16. Sheffield, N. C. & Bock, C. LOLA: enrichment analysis for genomic region sets and regulatory elements in R and Bioconductor. Bioinformatics 32, 587–589 (2016).

17. Kuleshov, M. V. et al. Enrichr: a comprehensive gene set enrichment analysis web server 2016 update. Nucleic Acids Research 44, W90 (2016).

18. Subramanian, A. et al. Gene set enrichment analysis: a knowledge-based approach for interpreting genome-wide expression profiles. Proc Natl Acad Sci U S A 102, 15545–15550 (2005).

19. Loyfer, N. et al. A DNA methylation atlas of normal human cell types. Nature 613, 355– 364 (2023).

20. Fritsche, K. et al. DNA methylation in human gastric epithelial cells defines regional identity without restricting lineage plasticity. Clinical Epigenetics 14, 193 (2022).

21. Takeuchi, C. et al. Precancerous nature of intestinal metaplasia with increased chance of conversion and accelerated DNA methylation. Gut 73, 255–267 (2024).

22. Elmentaite, R. et al. Cells of the human intestinal tract mapped across space and time. Nature 597, 250–255 (2021).

23. Thorell, K. et al. In Vivo Analysis of the Viable Microbiota and Helicobacter pylori Transcriptome in Gastric Infection and Early Stages of Carcinogenesis. Infect Immun 85, e00031–17 (2017).

24. Li, A. et al. Identification and validation of key genes associated with pathogenesis and prognosis of gastric cancer. PeerJ 11, e16243 (2023).

25. Nookaew, I. et al. Transcriptome signatures in Helicobacter pylori-infected mucosa identifies acidic mammalian chitinase loss as a corpus atrophy marker. BMC Med Genomics 6, 41 (2013).

26. Companioni, O. et al. Gene expression study and pathway analysis of histological subtypes of intestinal metaplasia that progress to gastric cancer. PLOS ONE 12, e0176043 (2017).

27. Kayisoglu, O. et al. Location-specific cell identity rather than exposure to GI microbiota defines many innate immune signalling cascades in the gut epithelium. Gut 70, 687–697 (2021).

28. Bartfeld, S. et al. In vitro expansion of human gastric epithelial stem cells and their responses to bacterial infection. Gastroenterology 148, 126–136.e6 (2015).

29. van de Wetering, M. et al. Prospective derivation of a living organoid biobank of colorectal cancer patients. Cell 161, 933–945 (2015).

30. Carithers, L. J. et al. A Novel Approach to High-Quality Postmortem Tissue Procurement: The GTEx Project. Biopreservation and Biobanking 13, 311–319 (2015).

31. Kang, B. et al. Parallel single-cell and bulk transcriptome analyses reveal key features of the gastric tumor microenvironment. Genome Biol 23, 265 (2022).

32. Li, N. et al. Single-cell transcriptomic profiling uncovers cellular complexity and microenvironment in gastric tumorigenesis associated with *Helicobacter pylori*. Journal of Advanced Research 10.1016/j.jare.2024.10.012 (2024) doi:10.1016/j.jare.2024.10.012.

33. Elad, A. et al. Sleeve gastrectomy reveals the plasticity of the human gastric epithelium. Nat Commun 16, 869 (2025).

34. Tsubosaka, A. et al. Stomach encyclopedia: Combined single-cell and spatial transcriptomics reveal cell diversity and homeostatic regulation of human stomach. Cell Rep 42, 113236 (2023).

35. Zheng, H.-C. et al. The role of Reg IV gene and its encoding product in gastric carcinogenesis. Hum Pathol 41, 59–69 (2010).

36. Naito, Y. et al. Reg IV is a direct target of intestinal transcriptional factor CDX2 in gastric cancer. PLoS One 7, e47545 (2012).

37. Bishnupuri, K. S. et al. Reg IV regulates normal intestinal and colorectal cancer cell susceptibility to radiation-induced apoptosis. Gastroenterology 138, 616–626, 626.e1–2 (2010).

38. Kim, H. et al. Hybrid identity and distinct methylation profiles of incomplete intestinal metaplasia in the stomach. Gut gutjnl-2025–335793 (2025) doi:10.1136/gutjnl-2025-335793.

39. Huang, K. K. et al. Mutational Signatures and Clonal Hematopoiesis in Intestinal Metaplasia across Countries with Varying Stomach Cancer Incidence. Cancer Discov 16, 497– 520 (2026).

40. Christian, J. A tale of two receptors: Bmp heterodimers recruit two type I receptors but use the kinase activity of only one. Proc Natl Acad Sci U S A 118, e2104745118 (2021).

41. Tsubosaka, A., et al. Stomach encyclopedia: Combined single-cell and spatial transcriptomics reveal cell diversity and homeostatic regulation of human stomach. Cell Reports 42, (2023).

42. Hong, F. et al. The critical role of BMP signaling in gastric epithelial cell differentiation revealed by organoids. Cell Regen 14, 18 (2025).

43. Vierbuchen, T. et al. AP-1 Transcription Factors and the BAF Complex Mediate Signal-Dependent Enhancer Selection. Mol Cell 68, 1067–1082.e12 (2017).

44. Love, M. I., Huber, W. & Anders, S. Moderated estimation of fold change and dispersion for RNA-seq data with DESeq2. Genome Biol 15, 550 (2014).

45. Koide, T., Koyanagi-Aoi, M., Uehara, K., Kakeji, Y. & Aoi, T. CDX2-induced intestinal metaplasia in human gastric organoids derived from induced pluripotent stem cells. iScience 25, 104314 (2022).

46. Polański, K. et al. BBKNN: fast batch alignment of single cell transcriptomes. Bioinformatics 36, 964–965 (2020).

47. Van de Sande, B. et al. A scalable SCENIC workflow for single-cell gene regulatory network analysis. Nat Protoc 15, 2247–2276 (2020).

48. Korsunsky, I. et al. Fast, sensitive and accurate integration of single-cell data with Harmony. Nat Methods 16, 1289–1296 (2019).

49. Jin, S. et al. Inference and analysis of cell-cell communication using CellChat. Nat Commun 12, 1088 (2021).

