## Supplementary Information for "Inflammatory traits shape gastric intestinal metaplasia in an altered epigenetic landscape"


#### Supplementary methods

##### Sample processing – CC cohort

Endoscopic biopsies (1 $mm^2$) were collected into Chillprotec media (Merck) and subsequently digested in 2 mg/ml collagenase type II (Sigma) at 37 °C for 1 h. Cells were washed by centrifugation in DMEM medium containing 10% heat-inactivated fetal calf serum (FCS; Biochrom, passed through a 70-um Nylon mesh (Falcon), and seeded onto a feeder layer of lethally irradiated 3T3-J2 cells by the addition of warm expansion medium (see Supplementary Table S2b). Cultures were kept at 37°C, 5% CO2 in a humidified incubator.

##### Single cell cloning on feeder cells – CC cohort

For the CC cohort, early passages of derived metaplastic and non-metaplastic cells were submitted to cell cloning, with a dilution factor of 1:10 per column, starting with 100,000 cells until reaching 10 cells per well. Diluted cells were seeded on 96 wells in duplicates on irradiated feeder cells by the addition of warm expansion medium (see Supplementary table 2b). Cultures were kept at 37°C, 5% CO2 in a humidified incubator. Culture medium was exchanged every 2–4 days and single clones passaged every 15–20 days at a ratio of 1:3. For passaging, culture medium was removed and spheroids together with Matrigel dissolved in cold ADF medium was changed every 3 days. After one week, single clones were selected and grown for another 3 weeks. Robust single cell colonies were selected and expanded during 3–4 passages until enough cells for further experiments were obtained. For long-term storage, spheroids were harvested in cold CryoSFM (1 mL per well; PromoCell), slowly frozen down at −80°C and transferred into liquid nitrogen.

#### Organoid differentiation – CC cohort

To grow cells as organoid cultures, expanded clones from IM or non-IM sites were digested by 0.05% trypsin for 30–60 s. The plate was shaken manually to remove feeder cells. Stem cell clones were removed by pipetting up and down several times. Subsequently cells were seeded on a drop of Matrigel and cultured as organoids, in 3D organoid medium (Supplementary Table 2b). Cultures were kept at 37°C, 5% CO2 in a humidified incubator. After 5 days of growth, differentiation was induced by culturing the organoids in expansion medium lacking Wnt3a and Rspo1 and cultures were kept for 3 days under these conditions before analysis.

#### Cell Isolation Procedure, PC cohort

Biopsy tissue was rinsed twice with a solution of PBS and Gentamicin (50 µg tissue/ml), and was allowed to rest for 30 minutes. The tissue was then transferred to a sterile petri dish and cut into 3-4 pieces using a scalpel. These tissue fragments were placed into a 15 mL centrifugal tube containing pre-thawed type II collagenase (2 mg tissue/ml), and were incubated on a shaker at 37°C for 40 minutes. Next, 10 mL of DMEM medium (consisting of 10% Fetal Calf Serum, 2 mM L-Glutamine, and 100 mM Pyruvate) was introduced into the same 15 ml centrifuge tube. The tissue-containing medium was gently agitated by squeezing with a syringe several times. The 15 ml centrifugal tube with the tissue and culture medium were centrifuged at 2500 rpm for 5 minutes, and the supernatant from the upper layer was discarded, while the 100 µl supernatant from the lower layer was retained. The pellet was resuspended in the remaining supernatant. The supernatant was discarded, and the pellet was washed with 500 µL of DMEM medium and centrifuged at 2000 rpm. Once again, the supernatant was discarded, and the pellet was resuspended in Fh20WR medium. The cells were then inoculated into 48-well or 96-well plates that contained adherent feeder cells. During the initial week of culture, an additional 2-2.5 µL of Rock inhibitor per 1 ml of Fh20WR medium was added. No further addition of Rock inhibitor was necessary beyond this initial week.

#### Organoid Cultivation Procedure, PC cohort

The intestinal metaplasia (IM) cells, which had been seeded on feeder cells in either 48-well or 96-well plates, were washed twice with PBS buffer. Subsequently, 100 µl of trypsin per well for 48-well plates or 50 µl per well for 96-well plates was added, and digestion was allowed for 3-4 minutes. Trypsin mixed with floating feeder cells was removed, and an equivalent amount of trypsin as mentioned above was then added to continue the digestion for 35-40 minutes. Afterwards, 200 µl of primary cell culture medium per well was introduced into the 48-well plates (or half for 96-well plates) to halt the digestion. IM cells containing the primary medium were transferred into a 15 ml centrifuge tube, gently agitated five times with a 1 ml syringe, and centrifuged at a speed of 1500 rpm for 5 minutes. The supernatant was discarded, and the pellet was resuspended in Matrigel that had been pre-thawed at 4 degrees Celsius. IM cells containing Matrigel were inoculated into a 24-well plate (40 µl Matrigel per well), allowed to rest in a constant temperature cell culture incubator for 15 minutes, and then 500 µl of complete IM medium per well was added. For the first day, 1 µl of Rock inhibitor per well was also included. On the 4th or 5th day of subculture, the complete IM medium was removed, and 500 µl of IM medium without Wnt and Rspo1 was added per well. This step was repeated on the 7th day. Medium was removed once more and replaced with an additional 500 µl of IM medium without Wnt and Rspondin1 per well. Depending on the growth of the organoids, cells were harvested on day 9 or 10.

#### Tissue and organoid immunostaining

Organoids were collected after organoid differentiation, mounted in HistoGel (Thermo Fisher Scientific, No. HG400-012) and fixed in paraformaldehyde 4% in PBS for 1 hr. Biopsies were fixed in 4 % paraformaldehyde in PBS and incubated overnight at 4 °C. Biopsies and organoids were processed in the Leica tissue processor and embedded in paraffin blocks; blocks were sectioned at 5 µm and samples were mounted on a slide and heated at 60° C for 1 h. Prior to staining, sections were deparaffinized in xylene and rehydrated through graded concentrations of ethanol, followed by 30 min incubation in antigen retrieval solution. For the immunostaining, slides were incubated with blocking buffer (1% BSA, 0.2% Triton X-100, in PBS) during 1 h at room temperature followed by an overnight incubation at 4°C of the antibodies in Supplemental Table S2a. After three washing steps with PBS 1x, secondary antibodies and DAPI were incubated for 30 min at room temperature. After three washing steps with PBS 1x, slides were mounted in antifade medium (Vector H-1300-10). Tissue images were acquired with a laser scanning microscope (LS8, Leica, Germany) and organoid images were obtained using a fluorescence microscope (Revolve, ECHO).

#### scRNA analysis

For the gut/IM atlas, read counts were obtained from the Gut Cell Atlas webpage (https://www.gutcellatlas.org). For Zhang et al. scRNA data[5], CellRanger processed data was downloaded from GEO. Data sets were filtered to remove unreliable cells and integrated using R package Seurat with integration by bbkNN[46]. Clusters were defined using known marker genes. PySCENIC[47] was used to estimate transcription factor activation in each cell.

For the stomach stromal scRNA atlas, data from GSE206785, GSE249874, GSE263018 and the Stomach encyclopedia dataset was downloaded from GEO and Short Read Archive. Data was re-processed using CellRanger v6 for GSE206785, GSE249874, GSE263018, and all data sets were integrated using R-package Seurat using standard preprocessing and using the Harmony[48] method to remove data-set and sample specific biases for embedding. Clusters were defined using the first 15 principal components and a resolution of 0.5. In a first step, major lineages (epithelium, stroma, immune cells) were identified. Epithelial cells and stromal cells were separated afterwards for a second round of integration using the same methods and using a resolution of 0.5. Clusters were defined based on known marker genes. CellChat[49] was used to identify interactions between epithelial and stromal cells in data from GSE249874. PseudoBulk differential expression analysis using DESeq2 was used to identify differentially expressed genes in stromal subpopulations between IM and healthy samples.

#### Scoring of cell population and tissue signatures

For bulk RNASeq samples, scores of stomach vs. colon and/or scRNA-Seq derived cell subpopulation signatures were computed either using GSVA independently for each data set, or a trimmed mean of the log2 fold changes of each IM sample vs. average healthy stomach samples was computed.

#### scRNA data and comparison of paired tissue and organoid samples from Yue et al.

We identified paired samples of tissue and organoids from the published bulk RNASeq data set and kept only those samples where the initial diagnosis was not altered after organoid culture. Samples were defined as “differentiation sustained” if the gene expression of ANPEP or SI in tissue was less than 4 times (log2FC 2) higher than in organoids and as “differentiation deficient” otherwise. scRNA data from the same publication was reprocessed starting from raw data provided at Gene Expression Omnibus using Seurat, with integration by Harmony. Epithelial cells were identified in an initial analysis and all analyses were done after removing all other cell types. Pseudo-bulk aggregation was performed per sample to assess the global expression of intestinal and gastric marker genes.

### Supplementary Figure Legends

#### Supplementary Figure 1: Stability of gene expression phenotype in IM clones and DNA mutation landscape

a) MDS plot based on most variable genes from RNASeq for individual clones and control samples in the CC cohort.

b) Intestine vs. Stomach score in clones of individual patients, healthy stomach and intestinal controls of the CC cohort

c) Number of detected mutations (SNV/Indels) per patient and sample in the CC cohort (left) and PC cohort (right)

d) High-impact mutations exclusive to the IM samples identified in a selection of known gastric cancer and IM driver genes

#### Supplementary Figure 2: Single-cell atlas of stomach and intestinal cells

a) UMAP of scRNA-seq data of large and small intestinal cells from Gut Cell Atlas integrated with healthy and metaplastic gastric cells from Zhang et al.

b) Proportion of cell populations across sampling site in the intestine (APD: appendix, REC: rectum) or stomach condition in scRNA-seq data.

c) Progressive accumulation of proximal intestine-like cells with increasing severity of IM in scRNA-seq data

d) Top marker genes for all cell populations from scRNA-seq data.

e), f) Estimated CDX2 TF activity (pySCENIC) across intestinal and gastric cell populations.

g) Expression levels of CDX2 and REG4 across cell populations and conditions

#### Supplementary Figure 3: Transcription factor landscape across in-vivo and ex-vivo stomach, intestinal and IM data sets

a) Expression of intestinal transcription factor genes relative (log2 fold change) to healthy stomach or non-IM stomach samples for *in-vivo* intestine, *ex-vivo* intestinal organoids, *in-vivo* IM, CDX2 knock-in and *ex-vivo* IM samples from this study. Values and symbols denote p-values of an unpaired t-test. Dots represent independent samples.

#### Supplementary Figure 4: Absorptive cell differentiation deficit in incomplete-like IM

a) Absolute expression (log2(TPM)) and expression difference (log2FC) between paired organoids and tissues of individual IM samples in bulk-RNAseq from Yue et al. A single ileum sample was included in the sustained group for comparison (asterisk)

b) Expression of selected differentiation and lineage markers in RNA-Seq of Yue et al. separately for sustained and deficient differentiation groups. Numbers denote unadjusted p-values of two-sided Wilcoxon tests between tissue and organoids.

c) Expression of selected differentiation and lineage markers in RNA-Seq of Yue et al. separately for tissue and organoids. Numbers denote unadjusted p-values of two-sided Wilcoxon tests between sustained and deficient differentiation groups.

d) Proportion of subpopulations in Wnt+ IM organoids, Wnt- IM organoids and IM tissue in scRNA data from Yue et al.

e) Pseudo-bulk expression of enterocyte differentiation associated genes in scRNA from Yue et al. Color under sample labels indicates the sustained/deficient status derived from bulk RNASeq of the same data. For one sample, no bulk RNASeq data was available.

f,g) Expression of enterocyte differentiation markers SI, ANPEP, MTTP and RBP2 in the CC (f) and PC (g) cohorts of this study.

#### Supplementary Figure 5: Similarity of CpG methylation profiles in CC and PC cohorts

a) MDS plot based on 1000 most variable methylation beta values in samples from the CC cohort

b) MDS plot based on 1000 most variable methylation beta values in samples from the PC cohort and healthy control samples from sleeve resections (Fritsche et al.). Colors indicate tissue condition. Healthy control samples are from stomach fundus (FD, FU), corpus (CD, CU) and antrum (AD, AU)

#### Supplementary Figure 6: Enrichment of AP-1 associated regions among CpGs differentially methylated between stomach antrum and other organs

a/b) Log odds ratios of enrichment of significantly hypomethylated (a) or hypermethylated (b) CpGs in selected genomic regions derived from Cistrome DB, Codex, Encode segmentation, Encode Transcription Factor Binding Sites, JASPAR DB TF motifs and genomic regions defined in the UCSC genome browser. Selected regions are those from Fig. 4 d/e. Top panel: Comparison of colon or small intestine epithelial cells to healthy stomach antrum samples from the WGBS atlas. Middle panel: Comparison of breast, liver, esophagus, kidney and pancreas epithelial cells to healthy stomach antrum from the WGBS atlas. Bottom panel: Comparison of healthy stomach corpus to healthy stomach antrum samples from the WGBS atlas. Color denotes significance (FDR < 5% of two-tailed hypergeometric test). Encode TFBS DB might contain more than one region for the same TF from different experiments, resulting in more than one point per sample. Blue lines mark AP-1 associated TFBS parameters.

c) Odds ratio of overlap of differentially methylated CpGs in IM vs. healthy stomach from this study and healthy organs vs. healthy stomach antrum from WGBS atlas. Top panel: Hypermethylated CpGs in both comparisons, separated by organ from WGBS atlas. Bottom panel: hypomethylated CpGs.

**Supplementary Figure 7: Reproducible CpG methylation changes upon IM in the HOXA3 locus**

a) DNA methylation beta values across CpGs of the HOXA3 locus showing (left to right) samples of the CC cohort, PC cohort, healthy stomach array and WGBS stomach and intestine. Blue or red bars at the left indicate significantly hypo- or hypermethylated CpGs in CC and/or PC cohorts. Additional color bars at the left show genomic segment type, CpG islands and intergenic/genic features. Colors on top indicate sampling site, condition and cohort.

Supp Fig. 1

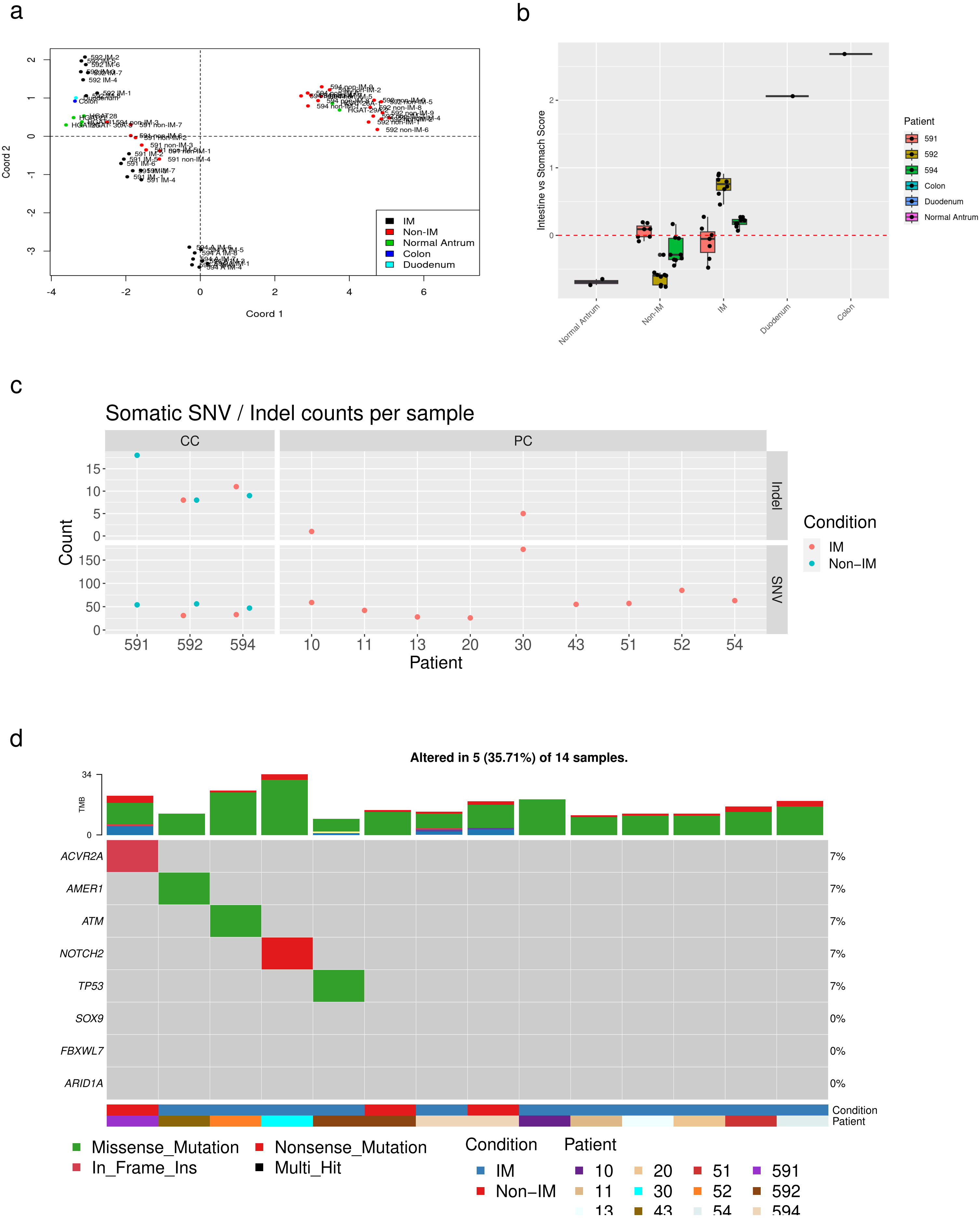

a
Coord 2
2
1
0
-1
-2
-3
-4
-2
0
2
4
6
Coord 1
592 IM-2
592 IM-5
592 IM-6
592 IM-3
592 IM-7
592 IM-4
592 IM-1
592 IM-8
Duodenum
Colon
HGAT28
HGAT27
HGAT31
594 non-IM-3
HGAT26
HGAT- 30A-3
591 non-IM-7
591 non-IM-6
591 non-IM-2
591 non-IM-3
591 non-IM-5
591 non-IM-1
591 IM-2
591 IM-5
591 non-IM-4
591 IM-6
591 IM-3
591 IM-7
591 IM -1
591 IM-4
594 non-IM-9
594 non-IM-2
594 non-IM-6
594 non-IM-4
594 non-IM-7
594 non-IM-5
594 non-IM-8
HGAT-26A-1
594 non-IM-1
HGAT-29A-2
592 non-IM-6
592 non-IM-5
592 non-IM-8
592 non-IM-9
592 non-IM-3
592 non-IM-4
592 non-IM-2
592 non-IM-1
592 non-IM-6
594 A IM-6
594 A IM-5
594 A IM-8
594 A IM-7
594 A IM-3
594 A IM-1
594 A IM-2
594 A IM-4
IM
Non-IM
Normal Antrum
Colon
Duodenum
b
Intestine vs Stomach Score
2
1
0
Normal Antrum
Non-IM
IM
Duodenum
Colon
Patient
591
592
594
Colon
Duodenum
Normal Antrum
c
Somatic SNV / Indel counts per sample
CC
PC
Indel
SNV
Count
15
10
5
0
150
100
50
0
591
592
594
10
11
13
20
30
43
51
52
54
Patient
Condition
IM
Non−IM
d
Altered in 5 (35.71%) of 14 samples.
TMB
34
0
ACVR2A 7%
AMER1 7%
ATM 7%
NOTCH2 7%
TP53 7%
SOX9 0%
FBXWL7 0%
ARID1A 0%
Condition
Patient
Missense_Mutation
In_Frame_Ins
Nonsense_Mutation
Multi_Hit
Condition
IM
Non−IM
Patient
10
11
13
20
30
43
51
52
54
591
592
594

Supp Fig. 2

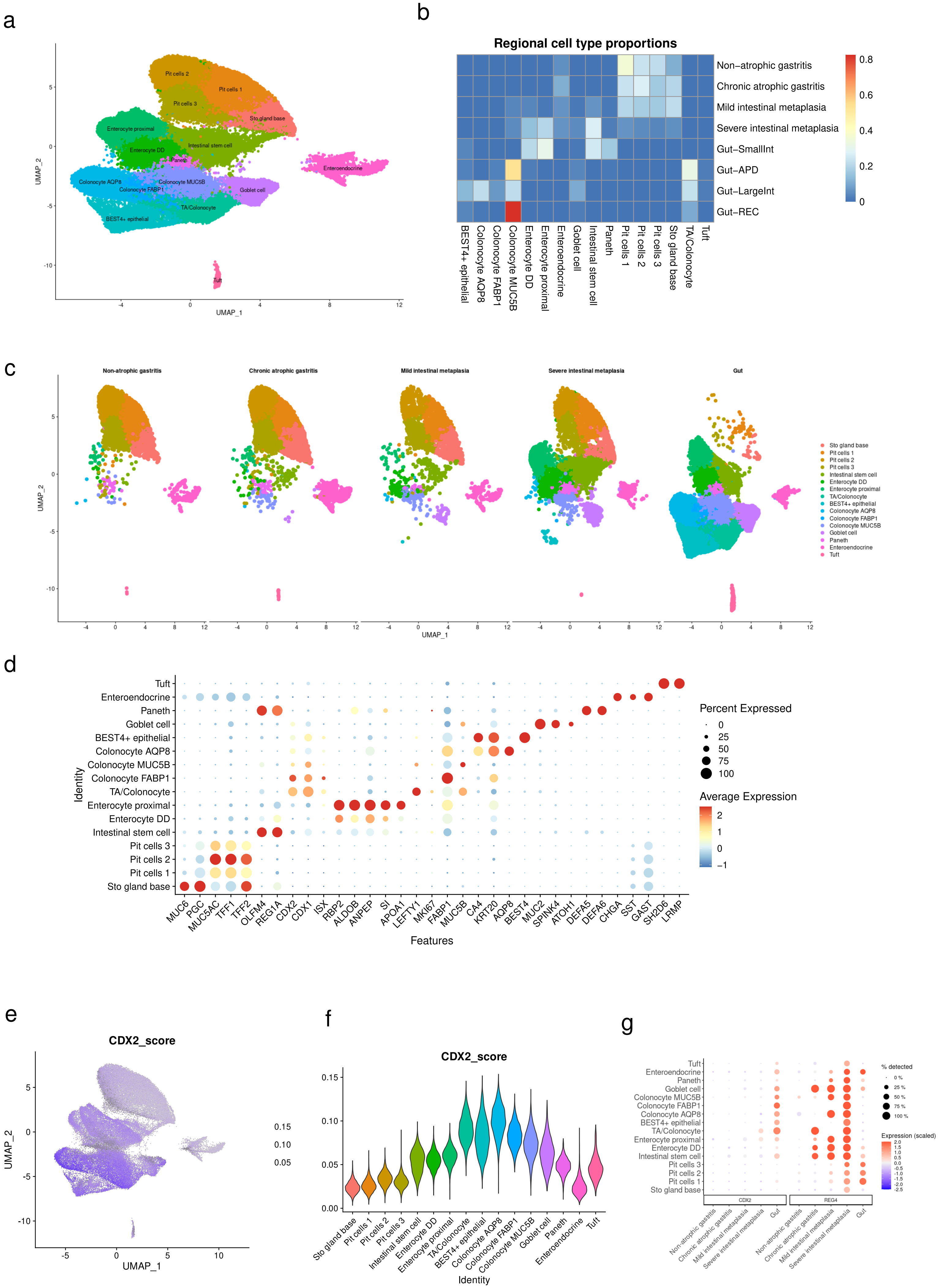

a
UMAP_2
5
0
-5
-10
Pit cells 2
Pit cells 1
Pit cells 3
Sto gland base
Enterocyte proximal
Intestinal stem cell
Enterocyte DD
Paneth
Enteroendocrine
Colonocyte AQP8
Colonocyte MUC5B
Colonocyte FABP1
Goblet cell
TA/Colonocyte
BEST4+ epithelial
Tuft
-4
0
4
8
12
UMAP_1
b
Regional cell type proportions
Non−atrophic gastritis
Chronic atrophic gastritis
Mild intestinal metaplasia
Severe intestinal metaplasia
Gut−SmallInt
Gut−APD
Gut−LargeInt
Gut−REC
BEST4+ epithelial
Colonocyte AQP8
Colonocyte FABP1
Colonocyte MUC5B
Enterocyte DD
Enterocyte proximal
Enteroendocrine
Goblet cell
Intestinal stem cell
Paneth
Pit cells 1
Pit cells 2
Pit cells 3
Sto gland base
TA/Colonocyte
Tuft
0.8
0.6
0.4
0.2
0
c
Non-atrophic gastritis
Chronic atrophic gastritis
Mild intestinal metaplasia
Severe intestinal metaplasia
Gut
UMAP_2
5
0
-5
-10
-4 0 4 8 12
-4 0 4 8 12
-4 0 4 8 12
-4 0 4 8 12
-4 0 4 8 12
UMAP_1
Sto gland base
Pit cells 1
Pit cells 2
Pit cells 3
Intestinal stem cell
Enterocyte DD
Enterocyte proximal
TA/Colonocyte
BEST4+ epithelial
Colonocyte AQP8
Colonocyte FABP1
Colonocyte MUC5B
Goblet cell
Paneth
Enteroendocrine
Tuft
d
Identity
Tuft
Enteroendocrine
Paneth
Goblet cell
BEST4+ epithelial
Colonocyte AQP8
Colonocyte MUC5B
Colonocyte FABP1
TA/Colonocyte
Enterocyte proximal
Enterocyte DD
Intestinal stem cell
Pit cells 3
Pit cells 2
Pit cells 1
Sto gland base
MUC6
PGC
MUC5AC
TFF1
TFF2
OLFM4
REG1A
CDX2
CDX1
ISX
RBP2
ALDOB
ANPEP
SI
APOA1
LEFTY1
MKI67
FABP1
MUC5B
CA4
KRT20
AQP8
BEST4
MUC2
SPINK4
ATOH1
DEFA5
DEFA6
CHGA
SST
GAST
SH2D6
LRMP
Features
Percent Expressed
0
25
50
75
100
Average Expression
2
1
0
−1
e
CDX2_score
UMAP_2
5
0
-5
-10
-5
0
5
10
UMAP_1
0.15
0.10
0.05
f
CDX2_score
0.15
0.10
0.05
0.00
Sto gland base
Pit cells 1
Pit cells 2
Pit cells 3
Intestinal stem cell
Enterocyte DD
Enterocyte proximal
TA/Colonocyte
BEST4+ epithelial
Colonocyte AQP8
Colonocyte FABP1
Colonocyte MUC5B
Goblet cell
Paneth
Enteroendocrine
Tuft
Identity
g
Tuft
Enteroendocrine
Paneth
Goblet cell
Colonocyte MUC5B
Colonocyte FABP1
Colonocyte AQP8
BEST4+ epithelial
TA/Colonocyte
Enterocyte proximal
Enterocyte DD
Intestinal stem cell
Pit cells 3
Pit cells 2
Pit cells 1
Sto gland base
CDX2
REG4
Non-atrophic gastritis
Chronic atrophic gastritis
Mild intestinal metaplasia
Severe intestinal metaplasia
Gut
Non-atrophic gastritis
Chronic atrophic gastritis
Mild intestinal metaplasia
Severe intestinal metaplasia
Gut
% detected
0 %
25 %
50 %
75 %
100 %
Expression (scaled)
2.0
1.5
1.0
0.5
0.0
-0.5
-1.0
-1.5
-2.0
-2.5

Supp Fig. 3

a

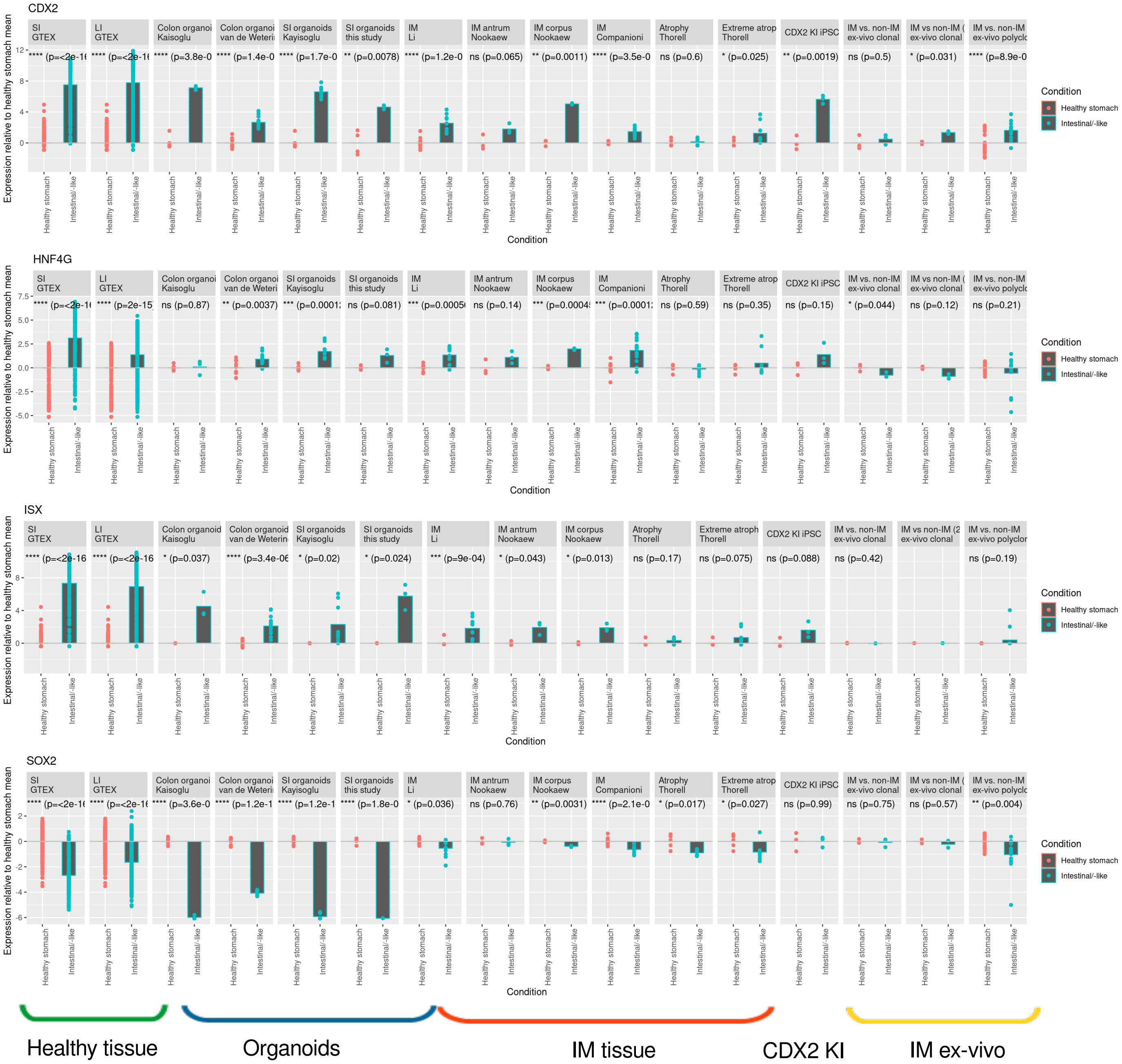

CDX2
Expression relative to healthy stomach mean
12
8
4
0
SI GTEX
**** (p=<2e-16
Healthy stomach Intestinal/-like
LI GTEX
**** (p=<2e-16
Healthy stomach Intestinal/-like
Colon organoi Kaisoglu
**** (p=3.8e-0
Healthy stomach Intestinal/-like
Colon organoi van de Weteri
**** (p=1.4e-0
Healthy stomach Intestinal/-like
SI organoids Kayisoglu
**** (p=1.7e-0
Healthy stomach Intestinal/-like
SI organoids this study
** (p=0.0078)
Healthy stomach Intestinal/-like
IM Li
**** (p=1.2e-0
Healthy stomach Intestinal/-like
IM antrum Nookaew
ns (p=0.065)
Healthy stomach Intestinal/-like
IM corpus Nookaew
** (p=0.0011)
Healthy stomach Intestinal/-like
IM Companioni
**** (p=3.5e-0
Healthy stomach Intestinal/-like
Atrophy Thorell
ns (p=0.6)
Healthy stomach Intestinal/-like
Extreme atrop Thorell
* (p=0.025)
Healthy stomach Intestinal/-like
CDX2 KI iPSC
** (p=0.0019)
Healthy stomach Intestinal/-like
IM vs. non-IM ex-vivo clonal
ns (p=0.5)
Healthy stomach Intestinal/-like
IM vs non-IM ( ex-vivo clonal
* (p=0.031)
Healthy stomach Intestinal/-like
IM vs. non-IM ex-vivo polyclo
**** (p=8.9e-0
Healthy stomach Intestinal/-like
Condition
Condition
Healthy stomach
Intestinal/-like

HNF4G
Expression relative to healthy stomach mean
7.5
5.0
2.5
0.0
-2.5
-5.0
SI GTEX
**** (p=<2e-16
Healthy stomach Intestinal/-like
LI GTEX
**** (p=2e-15)
Healthy stomach Intestinal/-like
Colon organoi Kaisoglu
ns (p=0.87)
Healthy stomach Intestinal/-like
Colon organoi van de Weteri
** (p=0.0037)
Healthy stomach Intestinal/-like
SI organoids Kayisoglu
*** (p=0.00012
Healthy stomach Intestinal/-like
SI organoids this study
ns (p=0.081)
Healthy stomach Intestinal/-like
IM Li
*** (p=0.00056
Healthy stomach Intestinal/-like
IM antrum Nookaew
ns (p=0.14)
Healthy stomach Intestinal/-like
IM corpus Nookaew
*** (p=0.00045
Healthy stomach Intestinal/-like
IM Companioni
*** (p=0.00012
Healthy stomach Intestinal/-like
Atrophy Thorell
ns (p=0.59)
Healthy stomach Intestinal/-like
Extreme atrop Thorell
ns (p=0.35)
Healthy stomach Intestinal/-like
CDX2 KI iPSC
ns (p=0.15)
Healthy stomach Intestinal/-like
IM vs. non-IM ex-vivo clonal
* (p=0.044)
Healthy stomach Intestinal/-like
IM vs non-IM ( ex-vivo clonal
ns (p=0.12)
Healthy stomach Intestinal/-like
IM vs. non-IM ex-vivo polyclo
ns (p=0.21)
Healthy stomach Intestinal/-like
Condition
Condition
Healthy stomach
Intestinal/-like

ISX
Expression relative to healthy stomach mean
8
4
0
SI GTEX
**** (p=<2e-16
Healthy stomach Intestinal/-like
LI GTEX
**** (p=<2e-16
Healthy stomach Intestinal/-like
Colon organoid Kaisoglu
* (p=0.037)
Healthy stomach Intestinal/-like
Colon organoid van de Weterin
**** (p=3.4e-06
Healthy stomach Intestinal/-like
SI organoids Kayisoglu
* (p=0.02)
Healthy stomach Intestinal/-like
SI organoids this study
* (p=0.024)
Healthy stomach Intestinal/-like
IM Li
*** (p=9e-04)
Healthy stomach Intestinal/-like
IM antrum Nookaew
* (p=0.043)
Healthy stomach Intestinal/-like
IM corpus Nookaew
* (p=0.013)
Healthy stomach Intestinal/-like
Atrophy Thorell
ns (p=0.17)
Healthy stomach Intestinal/-like
Extreme atroph Thorell
ns (p=0.075)
Healthy stomach Intestinal/-like
CDX2 KI iPSC
ns (p=0.088)
Healthy stomach Intestinal/-like
IM vs. non-IM ex-vivo clonal
ns (p=0.42)
Healthy stomach Intestinal/-like
IM vs non-IM (2 ex-vivo clonal
Healthy stomach Intestinal/-like
IM vs. non-IM ex-vivo polyclor
ns (p=0.19)
Healthy stomach Intestinal/-like
Condition
Condition
Healthy stomach
Intestinal/-like

SOX2
Expression relative to healthy stomach mean
2
0
-2
-4
-6
SI GTEX
**** (p=<2e-16
Healthy stomach Intestinal/-like
LI GTEX
**** (p=<2e-16
Healthy stomach Intestinal/-like
Colon organoi Kaisoglu
**** (p=3.6e-0
Healthy stomach Intestinal/-like
Colon organoi van de Weteri
**** (p=1.2e-1
Healthy stomach Intestinal/-like
SI organoids Kayisoglu
**** (p=1.2e-1
Healthy stomach Intestinal/-like
SI organoids this study
**** (p=1.8e-0
Healthy stomach Intestinal/-like
IM Li
* (p=0.036)
Healthy stomach Intestinal/-like
IM antrum Nookaew
ns (p=0.76)
Healthy stomach Intestinal/-like
IM corpus Nookaew
** (p=0.0031)
Healthy stomach Intestinal/-like
IM Companioni
**** (p=2.1e-0
Healthy stomach Intestinal/-like
Atrophy Thorell
* (p=0.017)
Healthy stomach Intestinal/-like
Extreme atrop Thorell
* (p=0.027)
Healthy stomach Intestinal/-like
CDX2 KI iPSC
ns (p=0.99)
Healthy stomach Intestinal/-like
IM vs. non-IM ex-vivo clonal
ns (p=0.75)
Healthy stomach Intestinal/-like
IM vs non-IM ( ex-vivo clonal
ns (p=0.57)
Healthy stomach Intestinal/-like
IM vs. non-IM ex-vivo polyclo
** (p=0.004)
Healthy stomach Intestinal/-like
Condition
Condition
Healthy stomach
Intestinal/-like

Healthy tissue
Organoids
IM tissue
CDX2 KI
IM ex-vivo

### Supp Fig. 4

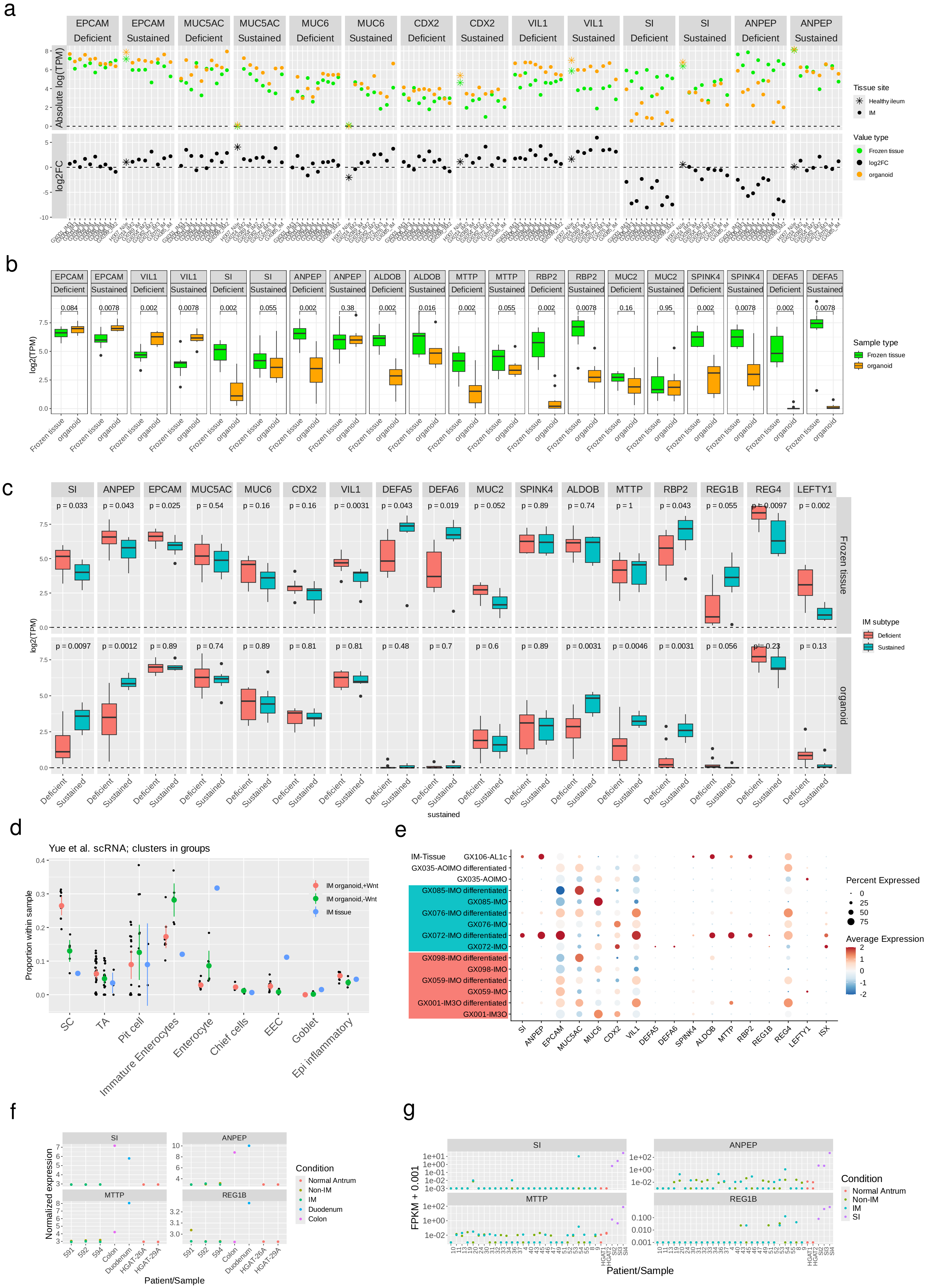

a
EPCAM Deficient
EPCAM Sustained
MUC5AC Deficient
MUC5AC Sustained
MUC6 Deficient
MUC6 Sustained
CDX2 Deficient
CDX2 Sustained
VIL1 Deficient
VIL1 Sustained
SI Deficient
SI Sustained
ANPEP Deficient
ANPEP Sustained
Absolute log(TPM)
8 6 4 2 0
log2FC
5 0 -5 -10
GX001_IM3 GX099_IM2
H007_Nile GX014_IM2 GX049_IM GX054_IM2 GX062_IM2 GX072_IM3 GX076_IM GX085_IM
Tissue site
Healthy ileum
IM
Value type
Frozen tissue
log2FC
organoid
b
log2(TPM)
7.5 5.0 2.5 0.0
EPCAM Deficient 0.084
EPCAM Sustained 0.0078
VIL1 Deficient 0.002
VIL1 Sustained 0.0078
SI Deficient 0.002
SI Sustained 0.055
ANPEP Deficient 0.002
ANPEP Sustained 0.38
ALDOB Deficient 0.002
ALDOB Sustained 0.016
MTTP Deficient 0.002
MTTP Sustained 0.055
RBP2 Deficient 0.002
RBP2 Sustained 0.0078
MUC2 Deficient 0.16
MUC2 Sustained 0.95
SPINK4 Deficient 0.002
SPINK4 Sustained 0.0078
DEFA5 Deficient 0.002
DEFA5 Sustained 0.0078
Frozen tissue organoid
Sample type
Frozen tissue
organoid
c
log2(TPM)
SI ANPEP EPCAM MUC5AC MUC6 CDX2 VIL1 DEFA5 DEFA6 MUC2 SPINK4 ALDOB MTTP RBP2 REG1B REG4 LEFTY1
Frozen tissue
7.5 5.0 2.5 0.0
p = 0.033
p = 0.043
p = 0.025
p = 0.54
p = 0.16
p = 0.16
p = 0.0031
p = 0.043
p = 0.019
p = 0.052
p = 0.89
p = 0.74
p = 1
p = 0.043
p = 0.055
p = 0.0097
p = 0.002
organoid
7.5 5.0 2.5 0.0
p = 0.0097
p = 0.0012
p = 0.89
p = 0.74
p = 0.89
p = 0.81
p = 0.81
p = 0.48
p = 0.7
p = 0.6
p = 0.89
p = 0.0031
p = 0.0046
p = 0.0031
p = 0.056
p = 0.23
p = 0.13
Deficient Sustained
sustained
IM subtype
Deficient
Sustained
d
Yue et al. scRNA; clusters in groups
Proportion within sample
0.4 0.3 0.2 0.1 0.0
SC
TA
Pit cell
Immature Enterocytes
Enterocyte
Chief cells
EEC
Goblet
Epi inflammatory
IM organoid,+Wnt
IM organoid,-Wnt
IM tissue
e
IM-Tissue GX106-AL1c
GX035-AOIMO differentiated
GX035-AOIMO
GX085-IMO differentiated
GX085-IMO
GX076-IMO differentiated
GX076-IMO
GX072-IMO differentiated
GX072-IMO
GX098-IMO differentiated
GX098-IMO
GX059-IMO differentiated
GX059-IMO
GX001-IM3O differentiated
GX001-IM3O
SI ANPEP EPCAM MUC5AC MUC6 CDX2 VIL1 DEFA5 DEFA6 SPINK4 ALDOB MTTP RBP2 REG1B REG4 LEFTY1 ISX
Percent Expressed
0 25 50 75
Average Expression
2 1 0 -1 -2
f
Normalized expression
SI
7 6 5 4 3
ANPEP
10 8 6 4
MTTP
8 7 6 5 4 3
REG1B
3.2 3.1 3.0
591 592 594 Colon Duodenum HGAT-26A HGAT-29A
Patient/Sample
Condition
Normal Antrum
Non-IM
IM
Duodenum
Colon
g
FPKM + 0.001
SI
1e+01 1e+00 1e-01 1e-02 1e-03
ANPEP
1e+02 1e+00 1e-02
MTTP
1e+02 1e+00 1e-02
REG1B
0.100 0.010 0.001
10 11 13 19 20 24 30 31 32 33 34 36 37 4 40 43 45 46 47 49 51 52 53 54 55 8 9 HGAT1 HGAT2 SI2 SI3 SI4
Patient/Sample
Condition
Normal Antrum
Non-IM
IM
SI

Supp Fig. 5

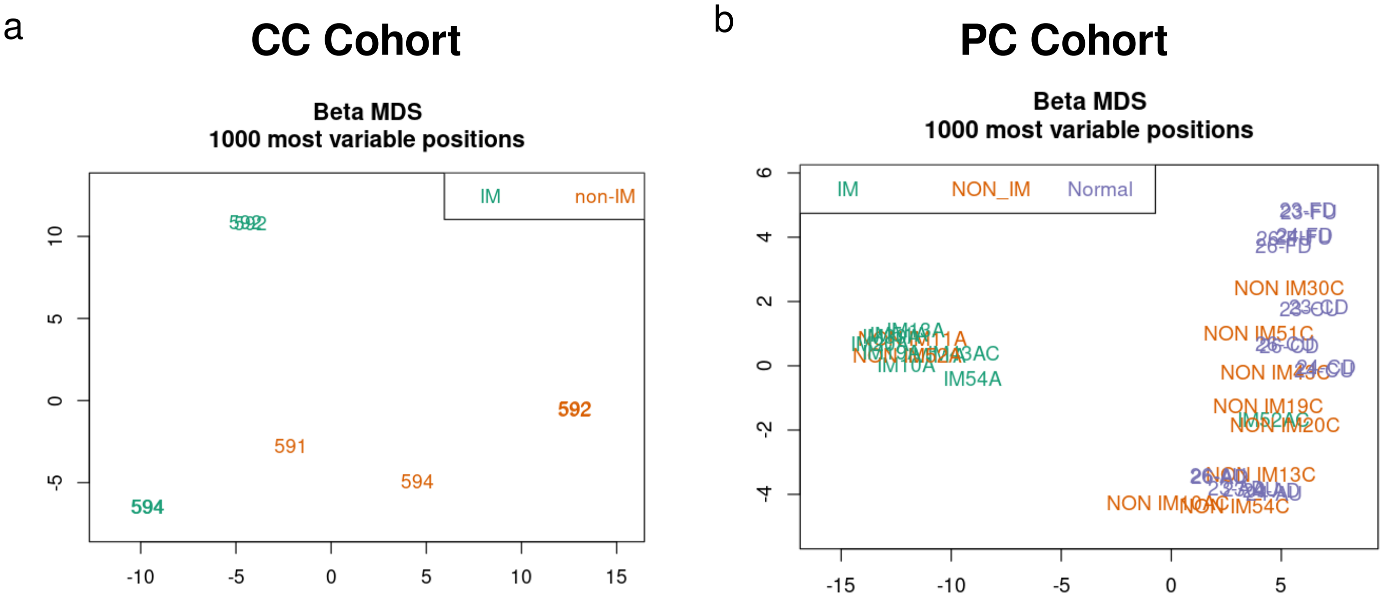

a
CC Cohort
Beta MDS
1000 most variable positions
IM
non-IM
10
5
0
-5
-10
-5
0
5
10
15
592
592
592
591
594
594
b
PC Cohort
Beta MDS
1000 most variable positions
IM
NON_IM
Normal
6
4
2
0
-2
-4
-15
-10
-5
0
5
IM13A
NON IM11A
IM20A
IM19A
IM43AC
NON IM52A
IM10A
IM54A
23-FD
23-FU
24-FD
24-FU
26-FU
26-FD
NON IM30C
23-CD
23-CU
NON IM51C
26-CU
26-CD
24-CD
24-CU
NON IM43C
NON IM19C
IM52AC
NON IM20C
NON IM13C
26-AU
26-AD
23-AD
23-AU
24-AD
24-AU
NON IM10AC
NON IM54C

### Supp Figure 6

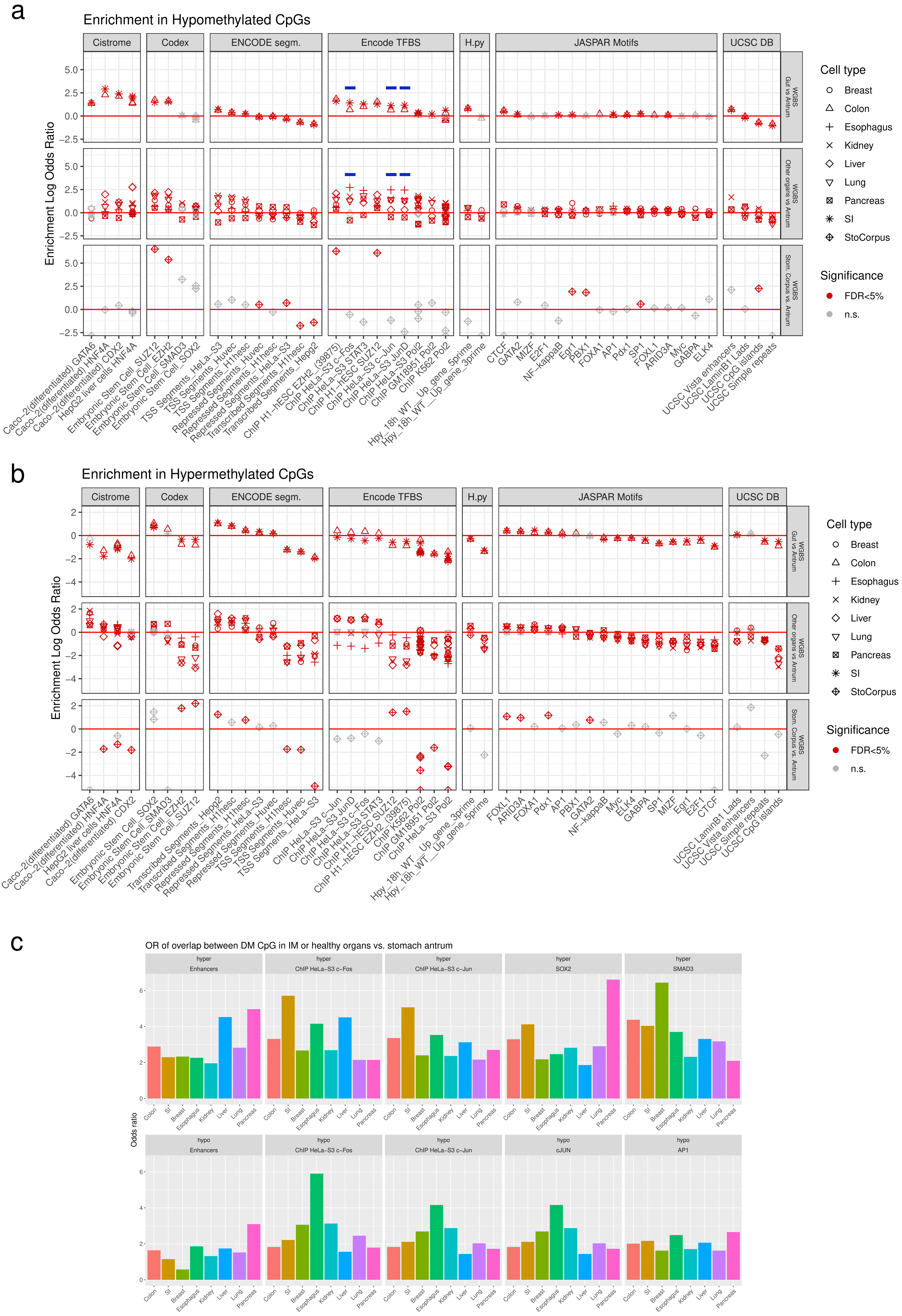

### Supp Fig. 7

a

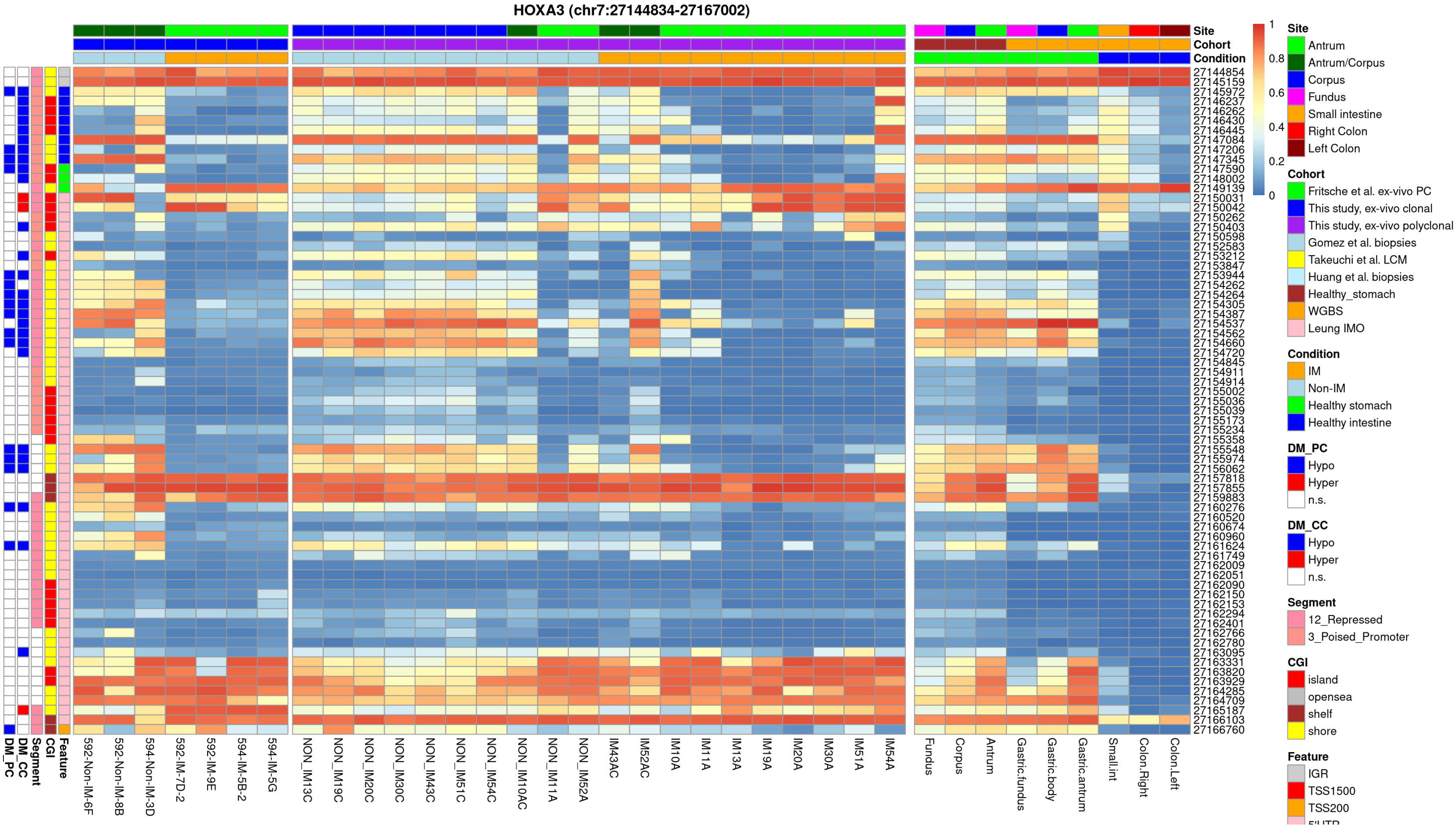


HOXA3 (chr7:27144834-27167002)
Site
Cohort
Condition
27144854
27145159
27145972
27146237
27146262
27146430
27146445
27147084
27147206
27147345
27147590
27148002
27149139
27150031
27150042
27150262
27150403
27150598
27152583
27153212
27153847
27153944
27154262
27154264
27154305
27154387
27154537
27154562
27154660
27154720
27154845
27154911
27154914
27155002
27155036
27155039
27155173
27155234
27155358
27155548
27155974
27156062
27157818
27157855
27159883
27160276
27160520
27160674
27160960
27161624
27161749
27162009
27162051
27162090
27162150
27162153
27162294
27162401
27162766
27162780
27163095
27163331
27163820
27163929
27164285
27164709
27165187
27166103
27166760
DM_PC
DM_CC
Segment
CGI
Feature
592-Non-IM-6F
592-Non-IM-8B
594-Non-IM-3D
592-IM-7D-2
592-IM-9E
594-IM-5B-2
594-IM-5G
NON_IM13C
NON_IM19C
NON_IM20C
NON_IM30C
NON_IM43C
NON_IM51C
NON_IM54C
NON_IM10AC
NON_IM11A
NON_IM52A
IM43AC
IM52AC
IM10A
IM11A
IM13A
IM19A
IM20A
IM30A
IM51A
IM54A
Fundus
Corpus
Antrum
Gastric.fundus
Gastric.body
Gastric.antrum
Small.int
Colon.Right
Colon.Left
1
0.8
0.6
0.4
0.2
0
Site
Antrum
Antrum/Corpus
Corpus
Fundus
Small intestine
Right Colon
Left Colon
Cohort
Fritsche et al. ex-vivo PC
This study, ex-vivo clonal
This study, ex-vivo polyclonal
Gomez et al. biopsies
Takeuchi et al. LCM
Huang et al. biopsies
Healthy_stomach
WGBS
Leung IMO
Condition
IM
Non-IM
Healthy stomach
Healthy intestine
DM_PC
Hypo
Hyper
n.s.
DM_CC
Hypo
Hyper
n.s.
Segment
12_Repressed
3_Poised_Promoter
CGI
island
opensea
shelf
shore
Feature
IGR
TSS1500
TSS200
5'UTR
